# Evidence for broad, sublethal caspase activation in the *C. elegans* oogenic germline

**DOI:** 10.64898/2026.11.30.770267

**Authors:** Laura Thomas, Zerubabel Kebede, Ana Curinha, Geraldine Seydoux

## Abstract

Oogenic germ cells develop in cysts connected by intercellular bridges. The shared cytoplasm is inherited by germ cells that grow into oocytes; all other germ cells are eliminated by apoptosis. Here we report that, in *C. elegans*, the core apoptotic machinery is activated at sublethal levels in all germ cells at pachytene exit. The Apaf-1 homolog, CED-4, enriches at the cytoplasmic face of the nuclear envelope in pachytene germ cells where it recruits and activates the caspase-3/9 homolog CED-3. Activation by CED-4 drives caspase-dependent turnover of more than half of all CED-3 molecules in the germline. Using a catalytically inactive *ced-3* mutant, we find that CED-3 and CED-4 co-accumulate in perinuclear complexes that likely represent arrested apoptosomes. These complexes form in every germ cell at pachytene exit, resolve in surviving oocytes, and become more prominent under stress conditions that increase the demand for cell death. Together, these findings suggest that CED-4 activates CED-3 at sublethal levels in all oogenic germ cells, possibly to prime them for apoptosis.

## Introduction

Apoptosis is a prominent feature of animal development and enables the removal of damaged or unnecessary cells to maintain tissue homeostasis (1). The core machinery controlling cell death — CED-3, CED-4, CED-9, and EGL-1 — was first identified through genetic screens in *C. elegans* and later found to be conserved across species (2–4). Studies of apoptosis in *C. elegans* somatic tissues have suggested that the BCL-2 homolog, CED-9, inhibits apoptosis by sequestering the pro-apoptotic Apaf-1 homolog, CED-4, at mitochondria (5,6). Apoptosis is activated during development in an invariant set of 131 somatic cells by the transcriptional activation of the BH3-only protein EGL-1, which binds CED-9 and displaces CED-4 (7,8). Released CED-4 translocates to the surface of the nuclear envelope (NE), where it activates the caspase-3/9 homolog, CED-3, committing the cell to apoptosis (Figure 1A). Activated CED-3 drives cell disassembly, including chromatin condensation and DNA fragmentation, loss of cell volume, and phosphatidylserine exposure to signal for engulfment by phagocytic cells.

**Figure 1.**
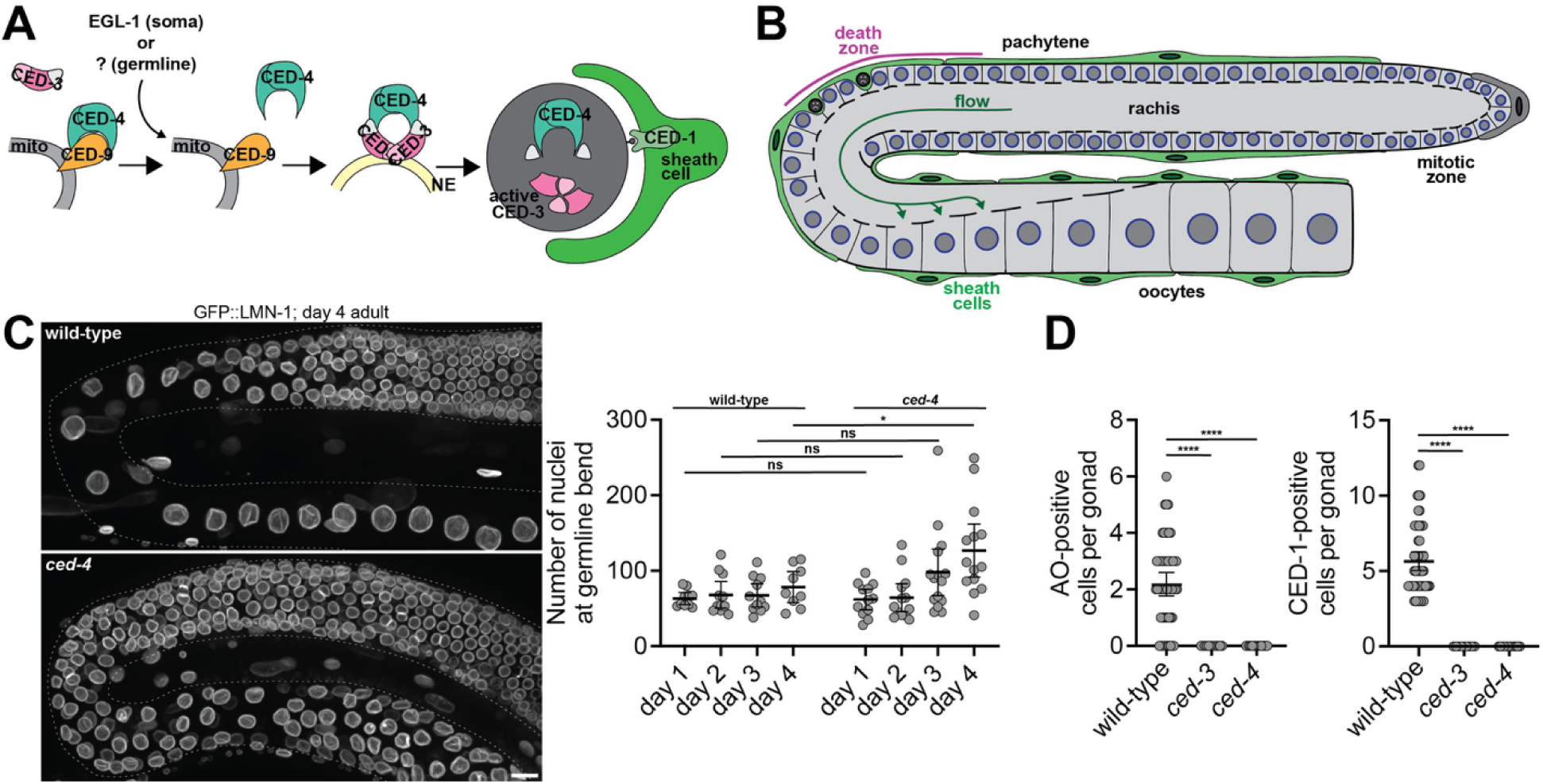
CED-3 and CED-4 are required for germline cell death. A. Schematic depicting the regulation of cell death by CED proteins. CED-9 is a transmembrane mitochondrial protein that, in healthy cells, binds and sequesters CED-4 at mitochondria. In programmed somatic cell death, EGL-1 displaces CED-4 from CED-9; the trigger to displace CED-4 in the germline remains unknown. Released CED-4 translocates to the NE, where it forms apoptosomes with CED-3 to catalyze CED-3 cleavage and activation. Cell corpses are then recognized by receptors such as CED-1 for engulfment by somatic sheath cells. B. Schematic depicting the germline organization of an adult *C. elegans* hermaphrodite. Germ cell nuclei proliferate in a syncytial cytoplasm before being enclosed by membrane to form individual oocytes. Germ cells contribute cytoplasm to the shared germline core (the rachis), which supports growing oocytes (green arrows). At pachytene exit cells undergo apoptosis (black cells) and corpses are engulfed by somatic sheath cells. Schematic is adapted from (19). C. Left: Representative confocal micrographs of GFP::LMN-1 (to denote nuclei) in day 4 wild-type versus *ced-4(syb10614)* mutant adults. Right: Quantification of the number of nuclei at the germline bend in wild-type versus *ced-4(syb10614)* day 1-4 adults. Error bars represent 95% CI for *n* ≥ *9* germlines. D. Left: Quantification of the number of acridine orange (AO)-positive cells per gonad arm in each indicated genotype. Error bars represent 95% CI for *n* ≥ *12* germlines. Right: Quantification of the number of CED-1-positive cells per gonad arm in each indicated genotype. Error bars represent 95% CI for *n* ≥ *9* germlines. Figure information: ****P < 0.0001; *P < 0.05; ns, not significant. Significance was determined using a one-way ANOVA. All images are maximum intensity projections. Scale bar = 10 μm.

The apoptotic machinery is also activated in the *C. elegans* germline where it has been estimated that greater than 50% of oogenic germ cells undergo cell death (9–12). The adult hermaphrodite germline is a tube-shaped syncytium where cells line the sides of the tube and are connected via small openings to a central shared cytoplasm (the rachis). At the distal end of the tube, germ cells proliferate before committing to meiosis at the transition zone. Germ cells spend an estimated 54–60 hours in the pachytene stage of meiosis, a highly active biosynthetic stage that produces the cytoplasm used to grow oocytes at the proximal end of the tube (Figure 1B) (10,13,14). As cells approach pachytene exit, they enter a “death zone” where a subset undergo apoptosis and are removed by somatic sheath cells that surround the germline.

Though germline apoptosis is conserved from *C. elegans* to mammals (15–18), its function and regulation remain unclear. Apoptosis has been proposed to cull damaged germ cells (19–21), however most apoptotic corpses arise from morphologically normal cells, suggesting that the majority of cells targeted for apoptosis are healthy (9). As all germ cells contribute material to the rachis, an alternative hypothesis is that apoptosis is used to eliminate “nurse cells”, cells that support the growth of oocytes but that do not become oocytes themselves (9,22,23). Several lines of evidence support this model: (1) apoptosis only occurs in oogenic, not spermatogenic, germlines (9,22,24), (2) material generated by pachytene nuclei has been observed to enter the shared cytoplasm and stream into growing oocytes (23), and (3) embryos laid by *ced* mutants are smaller and have reduced viability, suggesting that growing oocytes compete for available nutrients (25–27). Notably, rates of apoptosis increase in older animals, and aged *ced-3* and *ced-4* mutants exhibit defects in germline structure, suggesting that cell death contributes to germline homeostasis (9,25,27).

EGL-1 expression specifies the 131 somatic cell deaths but is not required for cell death in the germline under normal conditions (9,28). Recent studies have proposed that stochastic fluctuations in cell size at pachytene exit bias smaller cells toward apoptotic fate (29–31). However, it remains unclear whether reduced cell size is a cause or consequence of apoptosis.

To begin to address these questions, we have investigated how CED-3 and CED-4 localizations evolve during germline development. Early analyses of CED protein localization and function relied on transgenes and alleles generated by random mutagenesis. More recently, several groups have re-examined the core cell death pathway using CRISPR-Cas9 genome engineering to introduce tags at endogenous loci (32,33), but key discrepancies remain regarding the localization of endogenous CED-3 and CED-4 (34). To complement these studies, we have characterized new null and tagged *ced-3* and *ced-4* alleles. We find that CED-3 and CED-4 are highly expressed in all oogenic germ cells. CED-4 is distributed between the cytoplasmic face of the NE, a localization correlated with apoptosis, and mitochondria. CED-3 is primarily nucleoplasmic but is recruited to the NE where it is activated in a CED-4-dependent manner. Our observations suggest that, unlike in somatic cells, CED-4 activates CED-3 at sublethal levels in all germ cell nuclei, regardless of whether a cell is destined to live or die. We speculate that sublethal activation of the cell death program allows the germ cell syncytium to optimally balance nurse cell capacity with oocyte production.

## Results

### CED-3 and CED-4 are required for germline apoptosis

To examine germline apoptosis and its dependence on CED-3 and CED-4, we created two new null alleles using CRISPR-Cas9 genome editing (35). *ced-3(syb10655)* and *ced-4(syb10614)* are deletions of the catalytic p17 domain of *ced-3* and the entire coding sequence of *ced-4* (Figure S1A). Consistent with prior studies, we found that, compared to wild-type, *ced-3* and *ced-4* mutant germlines contained more cells in the bend region of the gonad and produced smaller oocytes; this phenotype became more severe with age (Figure 1C and S1B) (9,25,27,36). To identify dying cells, we used two independent markers: (1) the vital dye acridine orange (Figure S1C) and (2) two new endogenously tagged alleles of CED-1, a transmembrane receptor that accumulates at the surface of somatic sheath cells during corpse engulfment and has been widely used to mark apoptotic cells (Figure S1D) (37,39). Mutants that are defective in corpse clearance, including *ced-1* mutants, are impaired in acridine orange staining (40). Both CED-1::mNeonGreen and CED-1::wrmScarlet displayed wild-type numbers of acridine orange-positive cells, indicating that both fusions are functional (Figure S1D). As previously reported, in wild-type hermaphrodites, we observed more corpses in day 2 compared to day 1 hermaphrodite adults and no corpses in larvae or males (Figure S1C and D) (9,25). We often observed slightly more CED-1-positive cells than acridine orange-positive cells, possibly because these markers may recognize slightly different stages of corpse formation. We observed no corpses in *ced-3(syb10655)* and *ced-4(syb10614)* hermaphrodites (Figure 1D), confirming that these genes are essential for physiological cell death in the oogenic germline.

### CED-4 distributes between nuclear and cytoplasmic pools

To characterize the distribution of CED-4 in the germline and adult somatic tissues, we used CRISPR-Cas9 to endogenously tag CED-4. Two distinct localizations have been reported for CED-4 in non-apoptotic cells: mitochondria (7,32,41–43) and the NE (24,33,34,44–47). The CED-4 C-terminus is unstructured and ends in two cysteines that could potentially be post-translationally modified. To preserve these cysteines, we inserted tags upstream of the final six residues (KNFACC) to generate CED-4::mNeonGreen::KNFACC, CED-4::wrmScarlet::KNFACC, and CED-4::OLLAS::KNFACC. As these tags are internal to CED-4, we refer to them as CED-4::mNeonGreen-int, CED-4::wrmScarlet-int, and CED-4::OLLAS-int, respectively. For comparison, we also generated one strain in which the mNeonGreen tag was instead inserted in frame after the terminal cysteines: CED-4::mNeonGreen (Figure S2A).

To examine the distribution of the four tagged CED-4 alleles, we imaged cross-sections of the pachytene germline. We measured CED-4 fluorescence at the NE and in the rachis, and calculated a NE-to-rachis ratio for each tagged allele. CED-4::mNeonGreen-int, CED-4::wrmScarlet-int, and CED-4::OLLAS-int were each distributed between the NE and the rachis, with CED-4::wrmScarlet-int showing the highest accumulation at the NE (Figure 2A). In contrast, CED-4::mNeonGreen was present in the rachis and not enriched at the NE. The CED-4 fusions were not detectable in adult somatic tissues and were present at low levels in embryos as well as male and larval germlines (Figure S2B-E).

**Figure 2.**
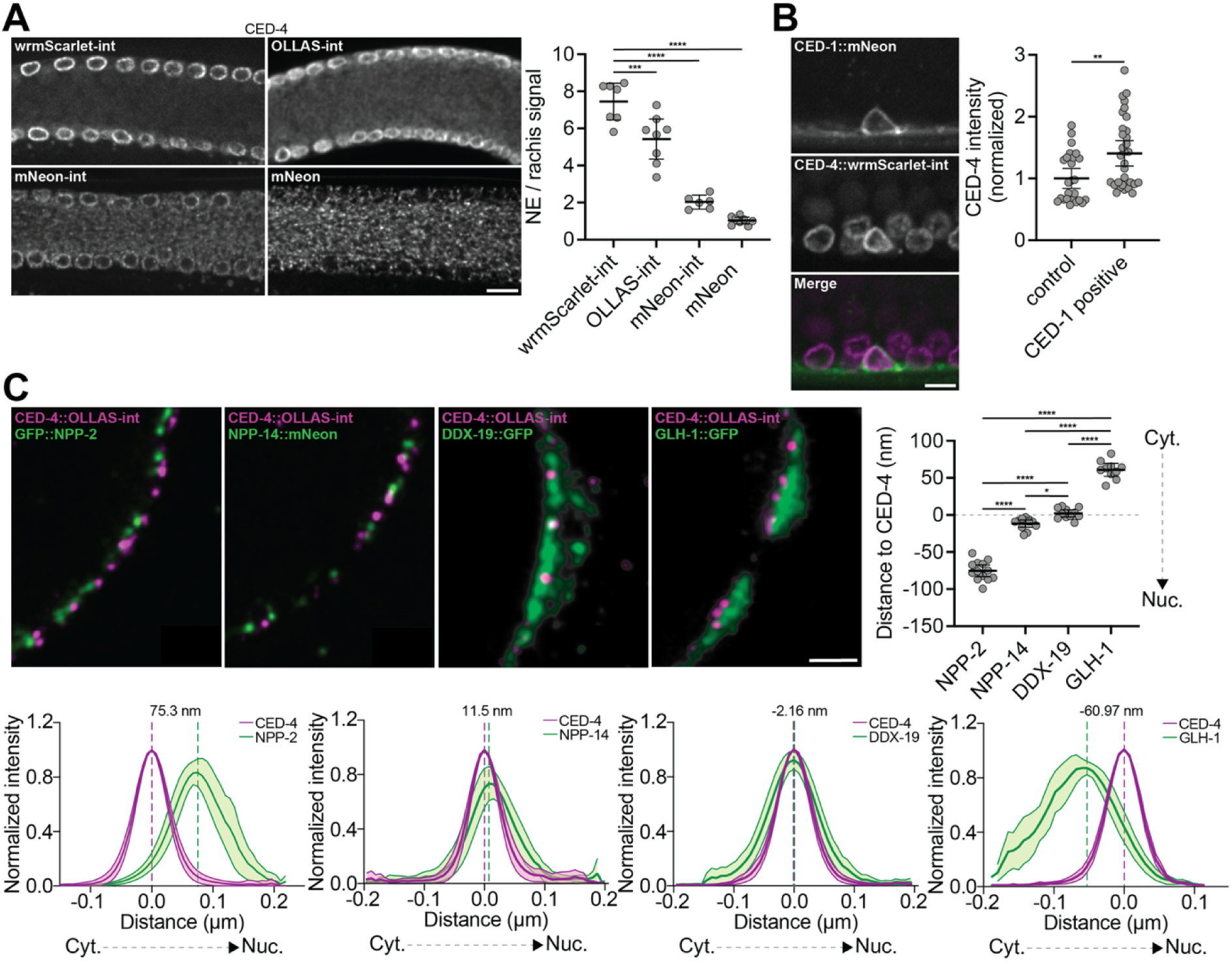
CED-4 distributes between the cytoplasmic face of the nuclear envelope and mitochondria. A. Left: Representative confocal micrographs of CED-4::wrmScarlet-int, CED-4::OLLAS-int, CED-4::mNeonGreen-int, or CED-4::mNeonGreen. Images are cross sections of the pachytene germline. Right: Quantification of the NE to rachis ratio for each indicated CED-4 tag. Error bars represent 95% CI for *n* ≥ *6* germlines. B. Left: Representative confocal micrographs of CED-4::wrmScarlet-int versus CED-1::mNeonGreen. Images are cross sections of germline bend nuclei. Right: Quantification of CED-4 intensity in apoptotic (CED-1-positive) versus neighboring non-apoptotic (control) cells. Error bars represent 95% CI for *n = 31* cells. C. Top left: Representative U-ExM micrographs of CED-4::OLLAS-int versus the symmetric nucleoporin GFP::NPP-2, the cytoplasmic nucleoporin NPP-14::mNeonGreen, the D granule marker DDX-19::GFP, or the P granule marker GLH-1::GFP. Top right: Quantification of the distance between CED-4 and each indicated protein at the NE. The average CED-4 localization is set at 0; negative values indicate that the protein is relatively closer to the nucleoplasm, and positive values indicate that the protein is relatively closer to the cytoplasm. Error bars represent 95% CI for *n* ≥ *10* nuclei. Bottom: Line scan quantification of CED-4 versus each indicated marker. Line scans represent the average for ≥ *10* nuclei. Figure information: ****P < 0.0001; ***P < 0.001; **P < 0.01; *P < 0.05. Significance was determined using an unpaired t-test (panel B) or a one-way ANOVA (all other panels). All images are single imaging planes. Scale bars = 0.5 μm (panel C), 5 μm (panel B), or 10 μm (panel A).

To determine the functionality of the four CED-4 fusions, we counted the number of apoptotic corpses in each strain. We observed wild-type numbers of corpses in worms expressing CED-4::wrmScarlet-int and CED-4::OLLAS-int (Figure S2F). Worms expressing CED-4::mNeonGreen-int exhibited a reduced number of apoptotic cells in the acridine orange assay but no significant difference in the CED-1 assay. In contrast, worms expressing CED-4::mNeonGreen exhibited reduced numbers of apoptotic corpses in both assays. Worms expressing CED-4::mNeonGreen *in trans* to untagged CED-4 also exhibited reduced apoptosis compared to wild-type (Figure S2G), suggesting that CED-4::mNeonGreen is a dominant negative allele that interferes with wild-type function.

CED-4 functions as an oligomer (47–51). We observed that the localization of CED-4::mNeonGreen-int shifted from the rachis to the NE when expressed *in trans* to untagged CED-4 or CED-4::wrmScarlet-int (Figure S2H). The distribution of CED-4::wrmScarlet-int did not change *in trans* to untagged CED-4 but shifted from the NE to the rachis when expressed *in trans* to CED-4::mNeonGreen. CED-4::mNeonGreen remained unchanged *in trans* to an untagged copy of CED-4 or CED-4::wrmScarlet-int. In combination with our functionality assays, these observations suggest that the pool of CED-4 that promotes cell death is associated with the NE. Consistent with the NE-associated pool of CED-4 being required for apoptosis, we found that CED-1-positive apoptotic cells accumulated higher concentrations of CED-4::wrmScarlet-int at the NE compared to their non-apoptotic neighbors (Figure 2B), in agreement with previous observations (7,34,46).

To determine where CED-4 accumulates on the NE, we used ultrastructure expansion microscopy (U-ExM) to examine where CED-4 localizes relative to the NE and perinuclear nuage, an assembly of RNA- and protein-rich granules that surround *C. elegans* germ cells (52). We found that CED-4::OLLAS-int colocalizes with the cytoplasmic nucleoporin NPP-14 and the D granule marker DDX-19 (53,54), but not with the symmetric nucleoporin NPP-2 or the P granule marker GLH-1 (Figure 2C and S2I). Consistent with our U-ExM results, we found that CED-4::wrmScarlet-int was enriched in cytoplasmic NPP-14- and DDX-19-, but not GLH-1-positive granules in oocytes (Figure S2J). We conclude that CED-4 accumulates on the cytoplasmic face of the NE, where it colocalizes with NPP-14 and DDX-19.

To determine whether CED-4 accumulates on mitochondria in the cytoplasm as previously reported (7,32,41–43), we compared the distribution of CED-4::mNeonGreen-int and CED-4::mNeonGreen to TMRE, a fluorescent dye that accumulates within mitochondria (55). Consistent with a recent report (32), we found that both CED-4 fusions concentrated along mitochondria and in puncta that associate with mitochondria in both the rachis and cytoplasm of oocytes (Figure S2K).

We conclude that CED-4 distributes between two pools: one at the cytoplasmic face of the NE, which correlates with apoptotic activity, and one that associates with mitochondria. Because CED-4::wrmScarlet-int and CED-4::OLLAS-int were the most functional and likely mirror the distribution of untagged CED-4, we used these two CED-4 fusions in all subsequent assays. For simplicity, we now refer to these constructs as CED-4::wrmScarlet and CED-4::OLLAS.

### CED-4 recruits CED-3 to the nuclear periphery

CED-3 is synthesized as an inactive zymogen that undergoes self-cleavage into three fragments: the N-terminal pro-domain, the catalytic p17 subunit, and the p13 subunit (56). Two distinct localizations have been reported for CED-3: mitochondria (32) or the nucleus/nuclear periphery (24,33,57,58). We used three tagged strains to examine CED-3 localization: a previously published CED-3::HA strain (59) and two newly generated strains: HA::CED-3 and CED-3::HA::p17 in which HA is inserted within the p17 domain (Figure S3A). Only the CED-3::HA strain exhibited wild-type levels of apoptotic cells (Figure S3B). HA::CED-3 and CED-3::HA::p17 exhibited reduced numbers of germline corpses when homozygous, yet we observed wild-type levels of cell death when the tagged alleles were present *in trans* to wild-type CED-3 (Figure S3C).

CED-3::HA was expressed primarily in nuclei throughout the germline, with low levels in the mitotic zone, increasing levels in pachytene, and highest levels in oocytes (Figure 3A). HA::CED-3 and CED-3::HA::p17 were similarly expressed (Figure S3D). CED-3::HA was nucleoplasmic but could also be detected at the NE, especially in nuclei exiting pachytene and in growing oocytes. In late pachytene, CED-3::HA accumulated on the cytoplasmic side of the NE and overlapped with CED-4 and NPP-14 (Figure 3B). CED-4 remained at the cytoplasmic face of the NE throughout pachytene and the germline bend (Figure S3E). The progressive relocalization of CED-3 to the NE was not observed in *ced-4(syb10614)* mutants, in which CED-3::HA remained inside nuclei in the late pachytene region (Figure 3B). Like CED-4, CED-3 was not expressed in adult somatic tissues (Figure S3F). We conclude that CED-3 is primarily a nucleoplasmic protein that is recruited to the cytoplasmic face of the NE at pachytene exit in a CED-4-dependent manner.

**Figure 3.**
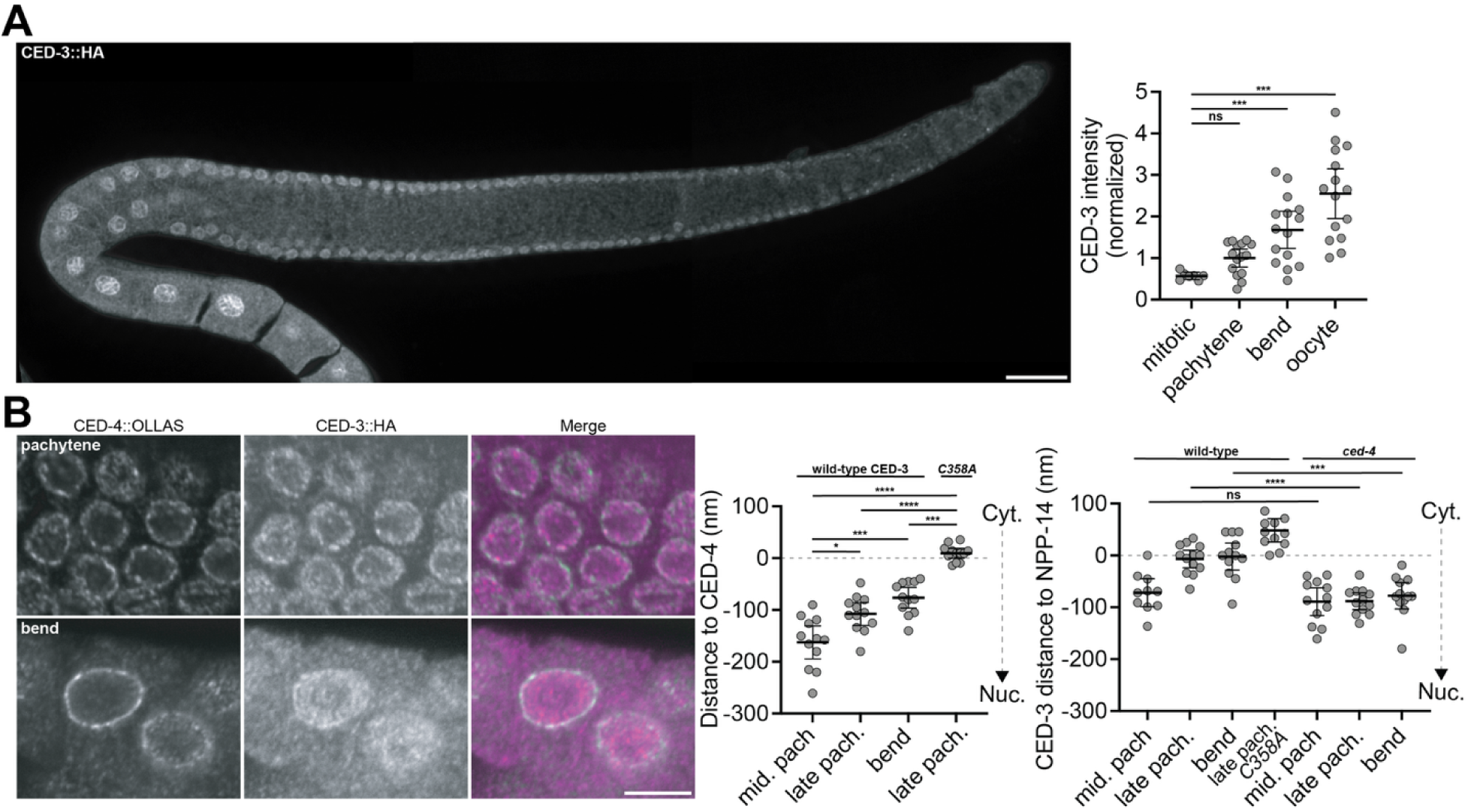
CED-4 recruits CED-3 to the nuclear envelope. A. Left: Representative confocal micrographs of the germline of a day 2 adult hermaphrodite expressing CED-3::HA. Right: Quantified expression of CED-3 across four germline regions; values are normalized to protein expression in the pachytene region. Error bars represent 95% CI for *n* ≥ *7* germlines. B. Left: Representative confocal micrographs of CED-4::OLLAS versus CED-3::HA at mid-pachytene or germline bend (late pachytene) nuclei. Middle: Quantification of the distance between CED-3 (wild-type or the *C358A* catalytic mutant) and CED-4 at the NE in each indicated region of the germline. Mid. pach. = mid-pachytene, late pach. = late pachytene. The average CED-4 localization is set at 0; negative values indicate that CED-3 is relatively closer to the nucleoplasm, and positive values indicate that CED-3 is relatively closer to the cytoplasm. Error bars represent 95% CI for *n = 12* nuclei. Right: Quantification of the distance between CED-3 (wild-type or the *C358A* catalytic mutant) and the nucleoporin NPP-14 in wild-type versus *ced-4(syb10614)* mutants. Error bars represent 95% CI for *n* ≥ *10* nuclei. Figure information: ****P < 0.0001; ***P < 0.001; *P < 0.05; ns, not significant. Significance was determined using a one-way ANOVA. All images are single imaging planes. Scale bars = 5 μm (panel B) or 20 μm (panel A).

### CED-3 is activated and turned over in a CED-4-dependent manner

Examination of CED-3::HA in CED-1-positive cells revealed that apoptotic cells exhibit reduced levels of nuclear CED-3 compared to their non-apoptotic neighbors (Figure 4A). We observed a similar reduction when HA::CED-3 and CED-3::HA::p17 were expressed *in trans* to untagged CED-3, suggesting that all three CED-3 cleavage products are turned over during apoptosis. Prior studies have shown that activated caspases are rapidly degraded by the proteasome (60–64). To test whether cleaved CED-3 is subject to degradation, we used RNAi to deplete PAS-6, a subunit of the 20S proteasome core. We found that, in *pas-6*(RNAi) animals, CED-1-positive cells maintained similar levels of CED-3::HA compared to their non-apoptotic neighbors (Figure 4B). Remarkably, we also noticed that CED-3::HA nuclear levels were 1.3-fold higher across all pachytene nuclei in *pas-6*(RNAi) animals compared to wild-type controls. This observation raised the possibility that CED-3::HA is activated and turned over in non-apoptotic cells.

**Figure 4.**
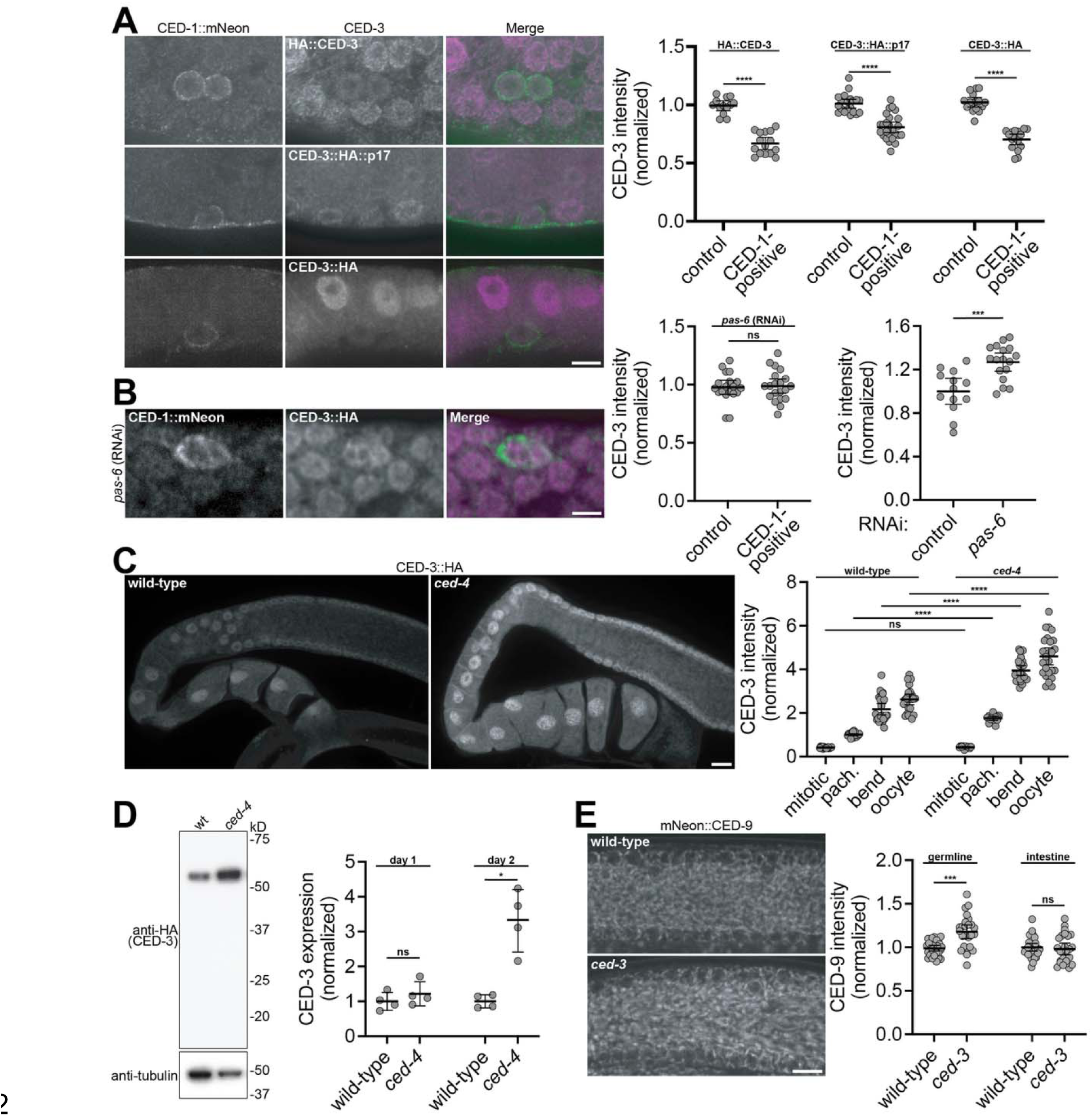
CED-3 is turned over following activation. A. Left: Representative confocal micrographs of each indicated CED-3 construct versus CED-1::mNeonGreen. Images are cross sections of germline bend nuclei. Right: Quantification of CED-3 intensity in apoptotic (CED-1-positive) versus neighboring non-apoptotic (control) cells. Error bars represent 95% CI for *n* ≥ *13* cells. B. Left: Representative confocal micrographs of CED-3::HA versus CED-1::mNeonGreen following *pas-6* RNAi. Images are cross sections of late pachytene germline nuclei. Middle: Quantification of CED-3 intensity in apoptotic (CED-1-positive) versus neighboring non-apoptotic (control) cells. Error bars represent 95% CI for *n* ≥ *19* cells. Right: Quantification of CED-3 intensity in control germlines or following *pas-6* RNAi. Error bars represent 95% CI for *n* ≥ *13* germlines. C. Left: Representative confocal micrographs of CED-3::HA in wild-type versus *ced-4(syb10614)* null mutant day 2 adult hermaphrodite germlines. Right: Quantification of CED-3 intensity at the NE in each indicated germline region; values are normalized to CED-3 expression in the wild-type pachytene region. Error bars represent 95% CI for *n* ≥ *10* nuclei. D. Left: Representative western blot analysis of CED-3::HA in wild-type versus *ced-4(syb10614)* null day 2 adults. Right: Quantification of CED-3 expression in wild-type versus *ced-4(syb10614)* null day 1 and day 2 adults. Values are normalized to tubulin as a loading control. Error bars represent 95% CI for N ≥ 3 independent experiments. E. Left: Representative confocal micrographs of mNeonGreen::CED-9 in wild-type versus *ced-3(syb10655)* mutants. Images are cross sections of the pachytene germline. Right: Quantification of CED-9 expression in the germline versus the intestine. Error bars represent 95% CI for *n* ≥ *25* germlines. Figure information: ****P < 0.0001; ***P < 0.001; *P < 0.05; ns, not significant. Significance was determined using a one-way ANOVA (panel C) or an unpaired t-test (all other panels). All images are single imaging planes. Scale bars = 5 μm (panels A and B) or 10 μm (panels C and E).

To test this hypothesis, we examined CED-3::HA intensity in *ced-4(syb10614)* animals that do not undergo robust CED-3 cleavage. We found that, in the mitotic zone, CED-3::HA nuclear intensity was similar between wild-type and *ced-4(syb10614)* germlines. In contrast, CED-3::HA levels were approximately 3-fold higher in nuclei throughout the pachytene, bend, and oocyte regions of *ced-4(syb10614)* animals (Figure 4C). To compare total CED-3::HA levels in wild-type and *ced-4* mutant animals, we performed western blot analysis to visualize CED-3. Consistent with rapid turnover of cleaved CED-3, we observed a single band at approximately 58 kDa corresponding to full length CED-3 but no smaller bands corresponding to cleavage products (Figure 4D). Furthermore, we did not observe CED-3 cleavage products in extracts containing HA::CED-3 or CED-3::HA::p17 (Figure S4A). Moreover, we observed that CED-3 levels were reduced in a CED-4-dependent manner following *ced-9* RNAi to induce cell death (Figure S4B). CED-3::HA levels were approximately 3-fold higher in *ced-4(syb10614)* mutants compared to wild-type (Figure 4D and S4B). To verify that turnover requires CED-3 catalytic activity, we created a CED-3(C358A)::HA fusion in which the catalytic cysteine in the CED-3 protease active site is mutated (see Figure S1A). As expected, we found that CED-3(C358A)::HA levels were 2 to 3-fold higher than wild-type as analyzed by western blot and immunofluorescence (Figure S4C and S4D).

Our data suggest that CED-3 is activated in healthy cells throughout the germline. A known CED-3 substrate is CED-9 (65). To determine whether CED-3 regulates CED-9, we tagged CED-9 with mNeonGreen at its N-terminus. The resulting mNeonGreen::CED-9 fusion was functional and expressed ubiquitously in embryos, larvae, males, and hermaphrodites, with the highest CED-9 levels in the germline and embryos (Figure S4E-H). CED-9 was expressed uniformly throughout the germline and localized to mitochondria as previously described (Figure S4I and J) (32–34,66). Consistent with constitutive CED-3 activation resulting in CED-9 cleavage and turnover, we observed increased CED-9 levels in *ced-3(syb10655)* mutant germlines, but not somatic cells where CED-3 is not expressed (Figure 4E). A control fluorescent fusion, NPP-14::mNeonGreen, was unchanged in *ced-3(syb10655)* mutant germlines (Figure S4K).

We conclude that CED-3 is activated throughout the oogenic germline in a manner that depends on CED-4 and CED-3 catalytic activity.

### CED-3(C358A) colocalizes with CED-4 in perinuclear puncta in late pachytene germ cells

Structural studies have stabilized the CED-3/CED-4 interaction using CED-3 catalytic mutants (49,51). We reasoned that examining CED-3(C358A)::HA might allow us to directly visualize CED-4/CED-3 complexes in the germline. Strikingly, CED-3(C358A)::HA accumulated in perinuclear puncta in all nuclei at pachytene exit (Figure 5A). These puncta contained colocalized CED-3(C358A)::HA and CED-4::OLLAS, did not form in *ced-4(syb10614)* mutants or in larval or male germ cells, and did not form in the presence of wild-type CED-3 (Figure 5A, 5B, S5A, and S5B). Using U-ExM, we found that the CED-3(C358A)::HA complexes accumulated on the surface of the NE (Figure 5B), but were distinct from other nuage condensates, namely D granules and P granules (Figure S5C). The nuclear periphery localization of these complexes is supported by quantification showing that these puncta localize just outside of the nucleoporin NPP-14 (see Figure 3B and S3E).

**Figure 5.**
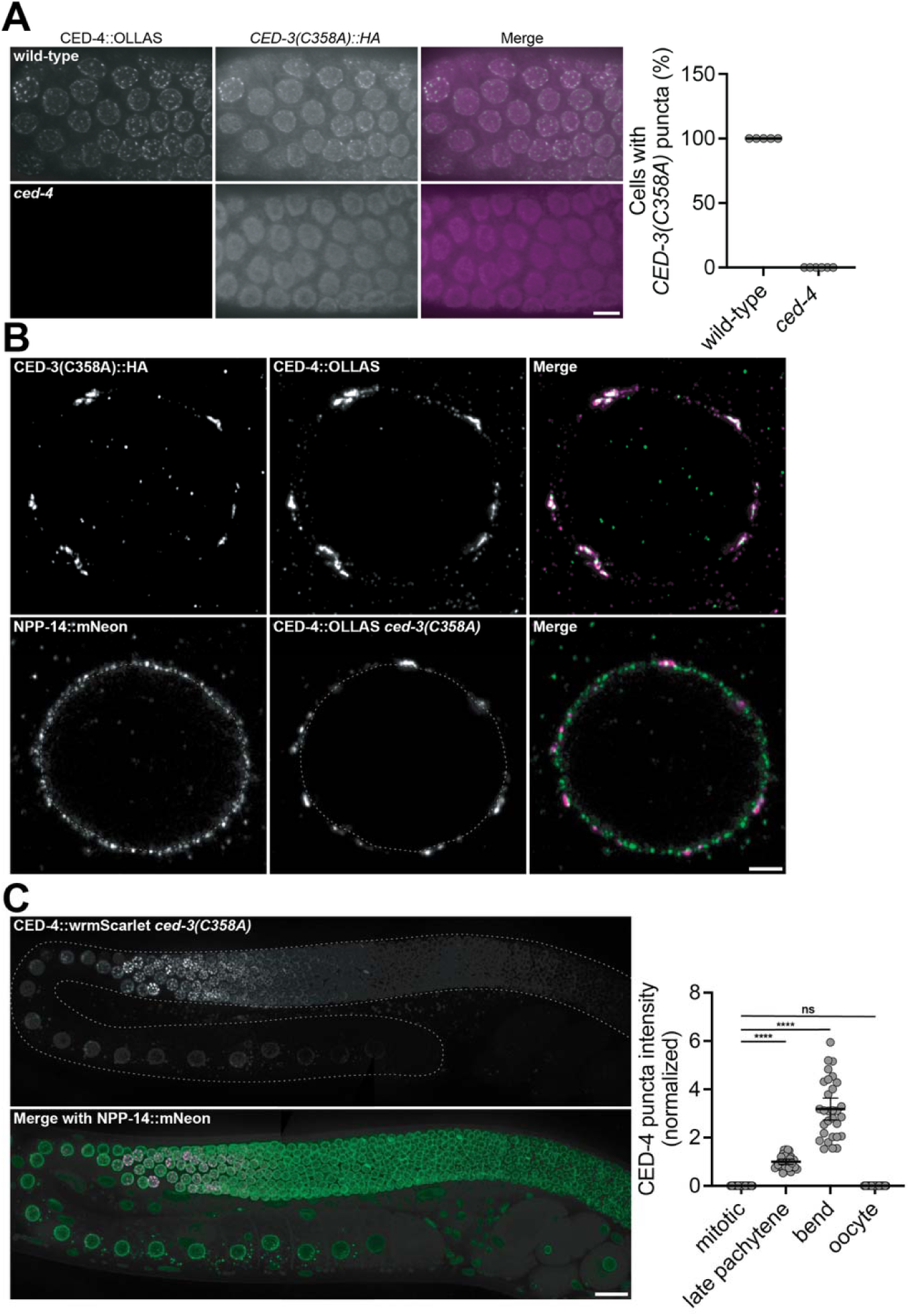
CED-3 is activated at the nuclear envelope in all late pachytene germ cells. A. Left: Representative confocal micrographs of *CED-3(C358A)::HA* versus CED-4::OLLAS or in a *ced-4(syb10614)* null mutant. Images are cross sections of nuclei from the late pachytene region. Right: Quantification of the percent of late pachytene nuclei with foci. *n* ≥ *5* germlines. B. Representative U-ExM micrographs of CED-4::OLLAS versus *CED-3(C358A)::HA* and NPP-14::mNeonGreen. Images are of late pachytene nuclei. C. Left: Representative confocal micrograph of CED-4::wrmScarlet versus the cytoplasmic nucleoporin NPP-14::mNeonGreen in a *ced-3(C358A)* catalytic mutant. Image is from a day 2 adult hermaphrodite. Right: Quantification of CED-3(C358A)/CED-4 complex intensity. Values are normalized to the late pachytene. Error bars represent 95% CI for *n = 30* nuclei. Figure information: ****P < 0.0001; ns, not significant. Significance was determined using a one-way ANOVA. Images in panel C are maximum intensity projections; all other images are single imaging planes. Scale bars = 1 μm (panel B), 5 μm (panel A) or 20 μm (panel C).

CED-3(C358A)::HA and CED-4::wrmScarlet complexes were absent from the mitotic zone, accumulated progressively through late pachytene, peaked at pachytene exit, and disassembled in oocytes (Figure 5C). This pattern mirrors CED-4::wrmScarlet levels at the NE in wild-type germlines (see Figure S2B). While CED-3(C358A)::HA complexes were present in 100% of nuclei at pachytene exit, we noticed that some nuclei exhibited brighter puncta than their neighbors. This variation in puncta intensity did not correlate strictly with germline position or cell size (Figure S5D). We conclude that CED-3(C358A)/CED-4 form complexes at the NE in every nucleus at pachytene exit, with a subset of nuclei forming brighter puncta.

### Assembly of CED-3(C358A)/CED-4 complexes scales with the demand for cell death

Prior studies have reported that apoptosis is required to maintain oocyte quality under stress conditions, including aging and starvation (20,26,67), potentially by decreasing the number of oocytes produced so that optimal provisioning for each oocyte can be maintained. Consistent with this, we observed a progressive increase in the number of CED-1-positive corpses with each day of adulthood in hermaphrodites, but not in unmated females, which have a significantly slower ovulation rate (Figure 6A and B). We also observed a CED-4-dependent, EGL-1-independent increase in cell death following starvation in hermaphrodites, but not in females (Figure S6A). Correlating with the increase in cell death, we observed an increase in the intensity of CED-3(C358A)/CED-4 puncta in aging and starved hermaphrodites (Figure 6A, 6C, and S6B). This increase in CED-3(C358A)/CED-4 complex intensity was blunted in aging females and did not occur following starvation (Figure 6A, 6C, and S6C). These observations suggest that germlines that continuously produce oocytes tune the level of cell death by increasing CED-3(C358A)/CED-4 complex formation.

**Figure 6.**
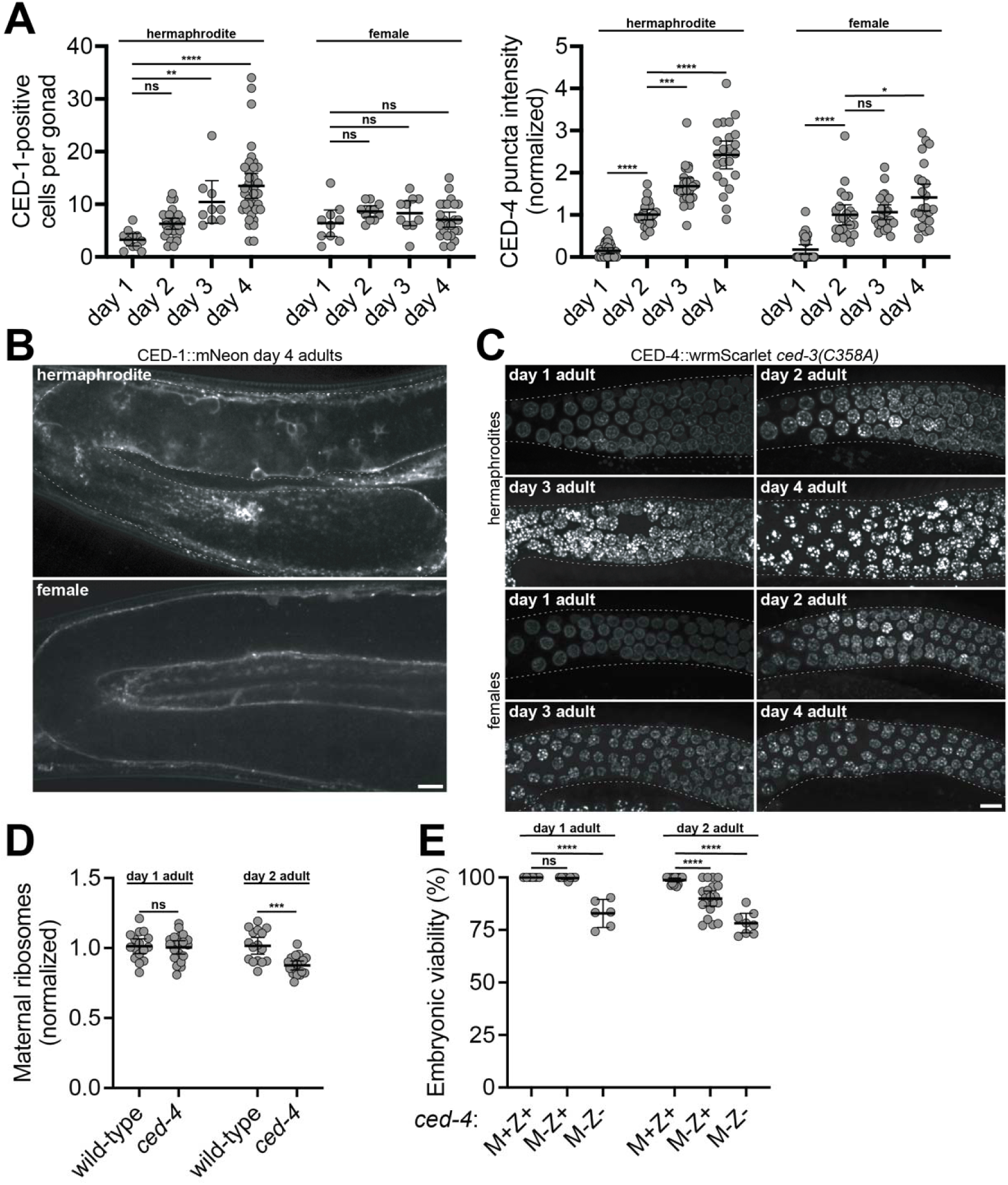
CED-3(C358A)/CED-4 complexes scale with the demand for cell death. A. Left: Quantification of the number of CED-1-positive germ cells in day 1-4 adult hermaphrodites versus females. Error bars represent 95% CI for *n* ≥ *9* germlines. Data are from images in panel B. Right: Quantification of CED-3(C358A)/CED-4 complex intensity. Values are normalized to day 2 adults. Error bars represent 95% CI for *n* ≥ *23* nuclei. Data are from images in panel C. B. Representative confocal micrographs of CED-1::mNeonGreen in day 4 adult hermaphrodites versus *fog-2* mutant females. C. Representative confocal micrographs of CED-4::wrmScarlet in *ced-3(C358A)* catalytic mutant day 1-4 hermaphrodites or females. Images are late pachytene nuclei. D. Quantification of maternal ribosomes (measured by fluorescence of the ribosome subunit RPS-6) in wild-type versus *ced-4* mutant 2- and 4-cell embryos derived from day 1 or day 2 adults. Error bars represent 95% CI for *n* ≥ *16* embryos. E. Embryonic viability of embryos laid by day 1 or 2 adults of the following genotypes: wild-type (M+Z+), *ced-4(syb10614)* null mutants (M-Z-), or *ced-4(syb10614)* mutants with only zygotic contribution of CED-4 (M-Z+). Error bars represent 95% CI for N ≥ 3 independent experiments with *n* ≥ *313* embryos. Figure information: ****P < 0.0001; ***P < 0.001; **P < 0.01; *P < 0.05; ns, not significant. Significance was determined using an unpaired t-test (panel D) or a one-way ANOVA (all other panels). Images in panel B are single imaging planes; images in panel C are maximum intensity projections. Scale bars = 10 μm.

Prior studies have suggested that the apoptotic culling of germ cells enables proper partitioning of material into surviving oocytes (9). *C. elegans* embryos rely on maternally contributed ribosomes for embryogenesis (68). To determine whether increased cell death ensures proper provisioning of oocytes in aging hermaphrodites, we examined the concentration of the ribosomal protein RPS-6 in embryos derived from *ced-4(syb10614)* hermaphrodites. In day 1 adults, which exhibit relatively low levels of apoptosis, we observed wild-type levels of maternally contributed ribosomes in *ced-4(syb10614)* mutants (Figure 6D). In contrast, day 2 *ced-4(syb10614)* mutants produced embryos with significantly fewer maternal ribosomes than wild-type. RPS-6 levels in the pachytene region were the same in wild-type and *ced-4(syb10614)* mutants (Figure S6D), indicating that reduced embryonic ribosomes were not due to impaired ribosome production.

To examine whether increased germline cell death enhances oocyte quality (25), we examined the embryonic viability of embryos generated from *ced-4(syb10614)* mutant females mated with wild-type males. All the embryos resulting from this cross inherit one wild-type allele from their fathers and so are competent for apoptosis, but derive from oocytes generated in an apoptosis-deficient germline. We observed 100% viability among the progeny laid by day 1 adults and reduced viability among the progeny of day 2 adults (Figure 6E). We conclude that apoptosis is not essential to maintain oocyte quality in the germline of young animals but becomes essential to maximize oocyte quality in older animals.

## Discussion

Here we use CRISPR-Cas9 to generate endogenous tags and precise mutations to examine CED-3 activation in the *C. elegans* germline. We find that CED-3 and CED-4 are highly expressed throughout the oogenic germline and colocalize at the NE in pachytene germ cells (Figure 7). Arrested CED-3(C358A)/CED-4 complexes accumulate at the NE during late pachytene and resolve when germ cells grow into oocytes. Formation of CED-3(C358A)/CED-4 complexes scales with the demand for apoptosis, with intense CED-3(C358A)/CED-4 puncta correlating with increased cell death under stress conditions. We propose that constitutive, sublethal CED-3 activation primes oogenic germ cells for apoptosis, allowing germlines to match oocyte production with nutrient availability.

**Figure 7.**
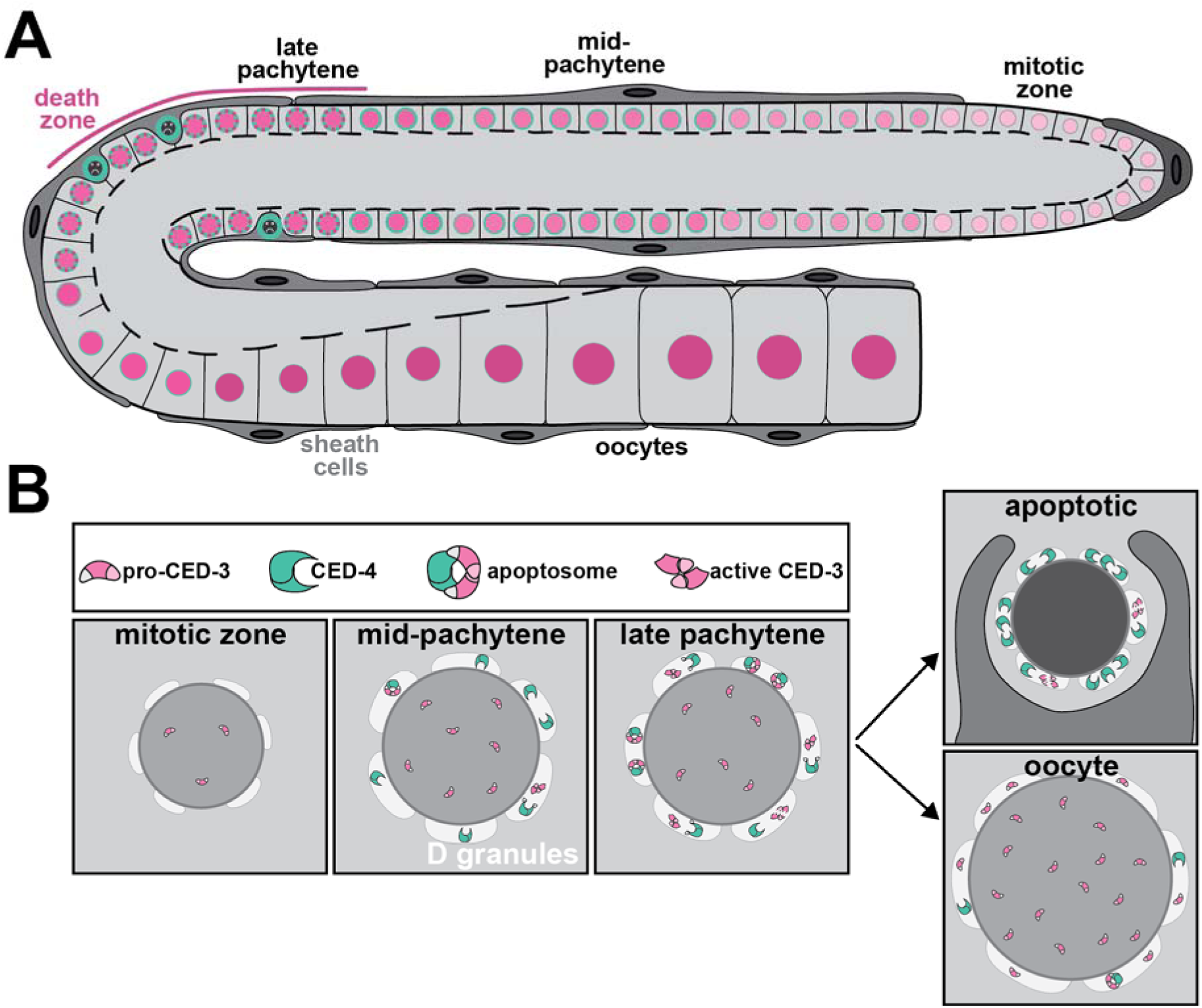
Proposed model for CED-4-mediated activation of CED-3 in the *C. elegans* germline. A. The cell death caspase CED-3 and the Apaf-1 homolog CED-4 are both highly expressed in the *C. elegans* oogenic germline. CED-3 (pink) is primarily nucleoplasmic and levels increase progressively from the mitotic zone to oocytes. CED-4 (teal) is not expressed in the mitotic zone, but accumulates progressively at the NE throughout mid- and late pachytene, before declining in oocytes. In every cell of the late pachytene germline, CED-4 recruits CED-3 to the NE where the two proteins form apoptosomes to activate CED-3. B. In the mitotic zone, CED-4 is not expressed and pro-CED-3 remains in the nucleoplasm. CED-4 progressively accumulates in perinuclear D granules (white) throughout the pachytene region, where it recruits and activates CED-3. Peak apoptosome formation occurs in the late pachytene germline, and CED-3 is turned over following cleavage and activation. In a subset of cells, CED-3 activation reaches a threshold sufficient to drive apoptosis. In the remaining cells, CED-4 levels at the NE decline, apoptosomes resolve, and the cell survives to develop into an oocyte.

### CED-4 and CED-3 colocalize at the nuclear envelope in healthy germ cells, a localization previously proposed to be restricted to apoptotic cells

The localization of CED-4 has been debated for decades. Early studies in *C. elegans* embryos found that CED-4, visualized by antibody staining, localized to mitochondria in healthy cells and relocalized to the NE upon induction of apoptosis (7). Combined with *in vitro*, cell culture, and yeast data showing that CED-4 and CED-9 interact physically (48,69–72), these observations led to a model in which CED-9 inhibits CED-4 in healthy cells by sequestering it at mitochondria (6). Mitochondrial localization of CED-4 in healthy cells has been supported by more recent studies, including one that visualized endogenously tagged CED-4 in embryos (32,41–43).

Tagging CED-4 at the C-terminus yielded a fusion protein that was localized predominantly at mitochondria and that behaved genetically like a dominant negative loss-of-function allele. In contrast, internal tags that preserved the C-terminal cysteine dipeptide were functional and distributed between the NE and mitochondria. Prior studies using endogenous antibodies, functional CRISPR tags, or transgenes to visualize CED-4 in the germline (24,33,34,44–46) have also reported CED-4 localization at the NE. Additionally, combining CED-4::mNeonGreen-int, which distributes between mitochondria and the NE, with an untagged copy of CED-4 increased CED-4::mNeonGreen-int localization to the NE. Together, these observations indicate that, unlike in the soma, in the germline, CED-9 is not sufficient to maintain CED-4 at mitochondria and that perinuclear localization of CED-4 is compatible with viability.

Prior studies using endogenous antibodies, CRISPR tags, and transgenes reported that CED-3 distributes between diffuse cytoplasmic and nuclear pools in the germline, with some studies also reporting perinuclear signal (24,33,57,58). A recent study reported that a partially functional CED-3::mNeonGreen fusion localizes to mitochondria in embryos (32). Using a fully functional CED-3::HA fusion, we found that CED-3 is primarily nucleoplasmic throughout the germline. Starting in late pachytene germ cells, CED-3 accumulates at the NE in a CED-4-dependent manner. We observed colocalization of CED-3 and CED-4 at the NE even in young animals where most germ cells survive to generate oocytes.

Our observations suggest that CED-4 recruits CED-3 to the NE. How, then, is CED-4 recruited to the NE? Prior studies have implicated the inner NE protein SUN-1 as well as the nucleoporin Nup107 in recruiting CED-4, and its homolog Apaf-1, to the NE (43,73). A prior study also reported that the cytoplasmic nucleoporin NPP-14 regulates CED-3 localization in the germline (57). Expansion microscopy revealed that CED-4 colocalizes with NPP-14 and the D granule marker DDX-19 at the cytoplasmic face of the NE. We have previously reported that perinuclear RNA granules including D granules are mislocalized to the cytoplasm in *npp-14* null mutants (74). Given that CED-4 overlaps extensively with D granules, it is possible that NPP-14 or nuage compartments play a role in CED-4 perinuclear recruitment.

### CED-3 is activated in perinuclear apoptosomes in every late pachytene germ cell

Consistent with CED-4 activating CED-3 in healthy cells, immunofluorescence and western blot analyses indicate that more than half of CED-3 molecules turn over in adult animals in a caspase-dependent manner. Using a CED-3 catalytic mutant to prevent CED-3 turnover, we observed CED-3(C358A)/CED-4 perinuclear puncta in every germ cell nearing pachytene exit. We propose that these complexes correspond to stalled apoptosomes that cannot be resolved by CED-3 cleavage. Perinuclear structures resembling the puncta we observe here were previously reported using antibodies to image endogenous CED-4 in a *ced-3* catalytic mutant (46). A recent paper also reported that apoptosomes induced in cell culture resemble amorphous, “cloud-like” structures (75). Atomic structures of CED-4/CED-3 complexes suggest that CED-4 forms an octamer that creates a hutch for CED-3 activation (49). CED-4 readily forms higher order structures *in vitro* and CED-3 has been reported to aid this oligomerization (47,51,75), consistent with the micron-sized puncta we observed in vivo.

Our results suggest that high expression of CED-3 and CED-4 in germ cells leads to partial CED-3 activation that is compatible with cell viability. Our findings are consistent with prior studies reporting expression of pro-cell death proteins in both healthy and apoptotic cells (33,76,77). A growing body of work also indicates that healthy cells can harbor significant levels of active caspases and survive transient apoptotic stimuli (78–80), including those that induce apoptosomes (75). We find that CED-3(C358A)/CED-4 complexes are ultimately resolved in growing oocytes, suggesting that germ cells have evolved mechanisms to protect from apoptosis. A study in mice reported that caspases are constitutively activated in oocytes to eliminate cells with meiotic errors, and that oocytes employ inhibitors of apoptosis (IAPs) to protect them from apoptosis (81).

In agreement with prior studies (24), we find that all three CED-3 cleavage products are significantly reduced in apoptotic cells, suggesting that activated CED-3 is itself turned over. Supporting this model, we and others find that CED-3 levels decrease in the presence of CED-4 and increase in the presence of CED-9 (70). Caspase activation has been studied extensively, yet relatively less is known about the fate of caspases once activated (80). Moreover, as germ cells develop in a syncytium, some mechanism must exist to prevent active caspases from spreading unchecked, yet how oocytes are protected remains unclear (16). Consistent with our finding that the proteasome subunit PAS-6 is required for robust CED-3 turnover, cell culture studies have shown that activated caspase-3 and Sf-caspase-1 are extremely labile and rapidly degraded by the proteasome (60–64). Other work has shown that IAPs suppress apoptosis by ubiquitinating active caspase-3 and caspase-7 (82,83). Additionally, the inflammatory caspase CASP1 undergoes autoproteolysis to limit the inflammation response (84). Degradation of activated caspases may therefore be a common strategy to limit apoptosis and inflammation.

### Hypothesis: sublethal caspase activation poises all germ cells for elimination by apoptosis

Why is CED-3 constitutively activated in all germ cells? One possibility is that activated CED-3 serves a non-apoptotic role in the germline. Non-cell death roles have been reported for caspases in *C. elegans* and other species (85–88). For example, during spermatogenesis, the apoptotic machinery has been repurposed to facilitate the removal of excess cytoplasm during sperm individualization (89). Our observation that maternal CED-3/CED-4 activity is not required to produce functional oocytes in young, well-fed animals, argues against an essential role during oogenesis. Rather, we favor the model that apoptosis serves to cull excess germ cells under conditions where nutrients, or biosynthetic capacity, become insufficient to support the growth of all germ cells into oocytes. In this context, one hypothesis is that an elevated baseline of active CED-3 enables oogenic germlines to rapidly respond to changes in biosynthetic capacity. Our finding that conditions that increase the rate of apoptosis also increase CED-3(C358A)/CED-4 complexes at the NE, suggests that germ cells evolved mechanisms to match the abundance of CED-4/CED-3 complexes to biosynthetic capacity. A priority for future studies will be to uncover the mechanisms that transform baseline CED-3 activation into a switch that fates some germ cells for survival and others for apoptosis after completion of their nurse cell function.

## Materials and methods

### *C. elegans* strains and culture

*C. elegans* were cultured using standard methods. Briefly, worms were maintained at 20°C on normal nematode growth media (NNGM) plates (IPM Scientific Inc. cat # 11006-548) seeded with OP50 bacteria. For all experiments worms were synchronized using vulval morphology to stage L4 larvae. For starvation experiments (Figure S6), staged worms were transferred to NNGM plates without OP50 and incubated at 20°C for 8 hr. Endogenous edits were performed using CRISPR-Cas9-mediated genome editing as previously described (35). Strains with a PHX strain and allele designation were generated by SunyBiotech. All strains used or generated in this study are described in Table S1. Strains have been deposited at the Caenorhabditis Genetics Center (CGC) or are available upon request.

### RNAi

RNAi was performed by feeding (90). RNAi vectors were obtained from the Ahringer or Open Biosystems libraries and sequence verified, or alternatively cloned from *C. elegans* cDNA and inserted into the L4440 RNAi vector (Addgene plasmid # 1654). RNAi feeding vectors were transformed into HT115 bacteria, grown to log phase in LB with 100 μg/mL ampicillin at 37°C, induced with 5 mM IPTG for 45 min, and plated on RNAi plates (50 μg/mL carbenicillin, 1 mM IPTG; IPM Scientific Inc. cat # 11006-529), and allowed to dry overnight at room temperature. For depletion of CED-9 and PAS-6, RNAi feeding was performed with L4 larvae for 24 hr at 20°C. For depletion of CED-1, RNAi feeding was performed at 20°C beginning with L1 larvae, and day 2 adults were obtained by picking L4 larvae.

### Immunofluorescence

For immunostaining of germlines and intestines, adults were dissected in 10 μL of L-15 media (Gibco cat # 21083-027) on poly-L-lysine slides and a coverslip was placed gently on top. Slides were immediately frozen on aluminum blocks pre-chilled with dry ice. After > 10 min, coverslips were removed and slides were fixed ≥ 24 hr in pre-chilled MeOH at -20°C. Slides were then incubated in pre-chilled acetone for 10 min at -20°C, and blocked in PBS-Triton (PBS, 0.1% Triton X-100, 0.1% BSA) for ≥ 30 min at room temperature. Slides were then incubated overnight in primary antibody in a humid chamber at 4°C. Slides were washed 3 x 10 min in PBS-Triton at room temperature, incubated in secondary antibody for 2 hr in a humid chamber at room temperature, and washed 3 x 10 min in PBS-Triton at room temperature. Slides were then washed 1x in PBS before being mounted using ProLong Glass Antifade Mountant with NucBlue (Thermo Fisher cat # P36981). Primary antibodies were diluted as follows: anti-HA C29F4 (1:100; Cell Signaling cat # 3724); anti-OLLAS (1:50; Nathans lab, JHU); anti-mNeonGreen (1:500; ChromoTek cat # 32F6). Secondary antibodies were diluted as follows: Alexa Fluor® 568 Goat Anti-Rabbit IgG (1:200; Invitrogen cat # A-11011); Alexa Fluor® 647 Goat Anti-Rat IgG (1:200; Invitrogen cat # A-21247); Fluorescein (FITC)-Goat Anti-Mouse IgG (1:100; Jackson ImmunoResearch cat # 115-095-003).

### Ultrastructure expansion microscopy (U-ExM)

Gonad spreading was performed based on previously published protocols (91,92). Briefly, 50 adult worms were dissected on a poly-L-lysine coated 3-square slide in 20 µL dissection solution (0.2x PBS; 10 mM levamisole; 1:1,000 Tween 20). The dissection solution was removed using a syringe and 100 µL of spreading solution (4% Paraformaldehyde; 3.6% Sucrose in water; 1% Lipsol in water, and 1% Sarcosyl in water) was added. Dissected worms were concentrated in the middle of the slide using an eyelash pick. The slide was left to dry at room temperature for one hour, followed by incubation at 37°C for one hour.

U-ExM was performed based on previously published protocols (93,94). After the gonad spreading protocol, the sample was rinsed with 1X PBS, and 100 µL of the anchor solution (1x PBS, 1.4% formaldehyde, and 2% acrylamide mixture prepared fresh) was added. The slide was incubated at 37°C overnight in a humid chamber. After washing with 1x PBS once, 100 µL of monomer solution (1x PBS, 23% sodium acrylate (w/v), 10% acrylamide, 0.1% N,N′-methylenebisacrylamide, 0.5% tetramethylethylenediamine (TEMED), and 0.5% ammonium persulfate) was added. A glass coverslip was put on top of the slide with the monomer solution. The humid chamber was incubated on ice for one hour and then moved to 37°C for another hour. Following gel polymerization, a 4-mm biopsy punch was used to create a punch from each sample. Punches were transferred to a 50 mL Falcon tube and incubated for 15 min at room temperature with gentle agitation. The 50 mL Falcon tubes were transferred to a water bath at 95°C for 1.5 hr with gentle agitation every 20 min. Punches were washed in water three times for 20 min each and kept overnight at room temperature with gentle agitation for the first round of gel expansion. Expanded punches were transferred to 1x PBS for 1 hr at room temperature and blocked with 2% BSA in PBS at 37°C for 30 min–1 h. This step reduced the gel size to ∼2x the original 4 mm width. Primary antibodies were diluted in 2% BSA in PBS and stained for 3 hr at 37°C with gentle agitation. After washing the punches three times for 10 min at room temperature in PBST (1x PBS, 0.1% Tween-20), secondary antibodies and DAPI were added for 3 hr at 37°C. This was followed by another round of washes with PBST (three times for 10 min at room temperature) and three washes with water for 20 min each. Gels were incubated in water overnight at room temperature with gentle agitation for the second round of gel expansion. Expansion factors were calculated by measuring the expanded punches with calipers and dividing the value measured by four (initial size of the gel after using the 4 mm biopsy punch). The gel expansion was consistently 3.9–4.1x.

Primary antibodies were diluted as follows: anti-HA C29F4 (1:50; Cell Signaling cat # 3724); anti-OLLAS (1:250; Invitrogen, cat # MA5-16125); anti-mNeonGreen (1:500; Proteintech cat # 29523-1-AP); anti-GFP (1:500; amsbio, cat # TP401). Secondary antibodies were diluted as follows: Alexa Fluor® 568 Goat Anti-Rabbit IgG (1:500; Invitrogen cat # A-11011); Alexa Fluor® 488 Donkey Anti-Rat IgG (1:500; Invitrogen cat # A-21208).

### TMRE and acridine orange labeling

For TMRE labeling, tetramethylrhodamine, ethyl ester (Thermo Fisher cat # T669) was diluted in OP50 to a final concentration of 30 μM and seeded on NNGM plates. Staged worms were transferred to TMRE plates and incubated at 20°C in the dark for 2-4 hr prior to imaging.

For acridine orange (AO) staining, AO (Thermo Fisher cat # A3568) was diluted in OP50 to a final concentration of 75 μg/mL (38) and seeded on NNGM plates. Staged worms were transferred to AO plates and incubated at 20°C in the dark for 1 hr. Worms were then transferred to OP50 plates without AO and incubated at 20°C in the dark for 3 hr prior to imaging.

### Imaging

For live imaging of germlines and somatic tissues, staged adults were transferred to the middle well of a 3-chambered slide (Thermo Fisher cat # 30-2066A) in 10 μL of L-15 media with 10 mM levamisole. 20 μm polystyrene beads (Bangs Laboratories Inc. cat # PS07003) were then added to support a coverslip (Marienfeld cat # 0107052). Samples were imaged using a Zeiss Axio Imager Z1 with a CSU-W1 SoRA spinning disk scan head, 1x/2.8x/4x relay lens, and an ORCA-Fusion BT digital CMOS camera (Hamamatsu) controlled by Slidebook 6.0 software (Intelligent Imaging Innovations). For lower resolution images of germlines, a 20 μm Z stack (1 μm step size) was captured using a 63x objective (Zeiss) with the 1x relay lens. For high resolution images, Z stacks were acquired using the 63x objective with the 2.8x relay lens. For images of whole animals, 120 μm Z stacks (1 μm step size) were captured using a 10x objective (Zeiss) with the 1x relay lens. As *C. elegans* germlines are sensitive to imaging-induced stress, care was taken to avoid compression, and all animals were imaged only once and maintained on the slide for <10 min.

Images were exported from Slidebook software and further analyzed using ImageJ or Imaris software.

U-ExM images were acquired using a Leica SP8 confocal microscope with a 63x/1.4 NA or 40x/1.30 NA oil immersion objective with 0.3 μm z-step size and a pixel size of 22.55 nm or 31.57 nm, respectively. Images were deconvolved with Leica’s lightning process software.

For presentation in figures, images were processed using ImageJ (Fiji) 2.9.0 software, adjusting only the minimum/maximum brightness levels for clarity with identical leveling between all images in a figure panel. Images presented in figures are maximum intensity projections or single focal planes as indicated in the legends.

### Image analysis

To quantify CED protein expression across different regions of the germline (Figure S2B, 3A, 4C, and S4I), intensities were measured from three regions of interest (ROIs) in each germline zone. Intensities were averaged, background subtracted, and normalized so that the average value for the pachytene zone equals 1.0. This method was also used to quantify CED-3 expression following *pas-6* RNAi (Figure 4B), CED-3 versus CED-3(C358A) expression (Figure S4D), CED-9 expression in a *ced-3* mutant (Figure 4E), NPP-14 expression in a *ced-3* mutant (Figure S4K), and germline expression of RPS-6 (Figure S6D).

To measure the NE to cytoplasm signal for different tagged CED-4 constructs (Figure 2A and S2H), a line was drawn using the line trace tool in ImageJ so that it passed through the rachis (cytoplasm), both sides of the NE, and the background. Average intensities for the cytoplasm, NE, and background were calculated and the background subtracted from the cytoplasm and NE values. Finally, the NE signal was divided by that of the cytoplasm.

To compare CED protein accumulation in healthy versus apoptotic cells (Figure 2B, 4A, and 4B), CED protein intensities were measured in CED-1-positive (apoptotic) cells and adjacent CED-1-negative (healthy) cells and normalized to the value for the healthy cell.

To quantify the area of CED-4 overlapped by DDX-19 (D granules) or GLH-1 (P granules) (Figure S5C), single imaging planes were cropped to isolate individual nuclei. The CED-4 and granule channels were thresholded to isolate CED-4 signal as well as granules. The thresholded granule image was then used to create a selection, which was then applied to the thresholded CED-4 image to measure the area of CED-4 overlapped by granules. As a control for non-specific colocalization, one image channel was then rotated 90° and the measurement was repeated. This thresholding method was also used to quantify CED-3(C358A)/CED-4 complex intensity (Figure 5C, 6A, S6B, and S6C).

To quantify the amount of maternally deposited ribosomes (measured by RPS-6::mCherry, Figure 6D), sum projections were taken for 2- and 4-cell stage embryos and an ROI was drawn around each embryo. The total RPS-6 intensity was measured for each embryo and divided by area. Values were normalized so that the average value for wild-type = 1.0.

To quantify the volume of cells with bright/intense CED-3(C358A)/CED-4 complexes (Figure S5D), Z stacks were exported into Imaris image analysis software version 9.5.1. The surface tool was used to measure the volume of cells with bright complexes as well as directly adjacent cells with dim complexes, using the GFP::PLC-1 PH domain marker to identify cell boundaries.

To perform the distance analyses (Figure 2C, 3B and S3E), a line was drawn from the cytoplasm into the nucleoplasm, and five intensity traces per nucleus were acquired for each channel. Three (Figure 3B and S3E) or one nucleus (Figure 2C) per germline was used to perform these quantifications. Each trace was normalized to its peak intensity, and the distance between the channel 1 and channel 2 peaks was calculated. Traces were aligned by setting the channel 1 peak to x = 0, with channel 2 shifted by the same offset. The aligned traces were averaged for each nucleus, and these per-nucleus means were pooled to calculate the overall mean and standard deviation, plotted in the same way as the per-nucleus analysis.

### Western blot analysis

For each sample, 50 staged worms were picked into 16.5 uL of PBS with added protease inhibitors (Roche cat # 11836170001; Thermo Fisher cat # 78429) and flash frozen in N_2_(l). Lysates were then thawed and 6 uL 1M DTT and 7.5 uL 4X LDS sample buffer (Invitrogen cat # NP0007) were added, then samples were boiled at 100°C for 10 min. Lysates were then spun at 13,000 rpm for 3 min at room temperature and cleared supernatants were transferred to fresh tubes. Lysates were run on 4-12% Bis-Tris gels (Thermo Fisher cat # NP0329BOX) and transferred onto PVDF membranes (Millipore cat # ISEQ00010). Membranes were blocked in PBS-T (PBS, 0.1% Tween-20) with 5% milk for 1 hr, then incubated in primary antibody overnight at 4°C. Membranes were washed 3 x 10 min in PBS-T, then incubated in secondary antibody for 2 hr at room temperature. Membranes were then washed 3 x 10 min in PBS-T before visualization with pico or femto chemiluminescence substrate (Thermo Fisher cat # 34580; Thermo Fisher cat # 34096). Membranes were first probed for HA, then stripped with stripping buffer (Thermo Fisher cat # 21059) before being probed for tubulin. Primary antibodies were diluted in PBS-T with 5% milk as follows: anti-HA C29F4 (1:25,000; Cell Signaling cat # 3724); anti-tubulin (1:5,000; Sigma-Aldrich cat # T6119). Secondary antibodies were diluted in PBS-T with 5% milk as follows: Goat-anti-Rabbit HRP (1:5,000; Jackson ImmunoResearch cat # 111-035-003); Goat-anti-Mouse HRP (1:10,000; Jackson ImmunoResearch cat # 115-035-205). Band intensities were quantified using ImageJ by normalizing the value for CED-3::HA to that of tubulin.

### Embryonic viability analysis

To compare embryonic viability of wild-type (M+Z+), *ced-4* mutants (M-Z-) or mutants with only zygotic *ced-4* contribution (M-Z+) (Figure 6E), staged *fog-2* mutant females were mated with males overnight at 20°C. The next day, 5 mated females were transferred to individual NNGM plates and allowed to lay progeny for 2 hr at 20°C. Adults were then removed and the number of embryos on each plate was counted. Plates were then incubated at 20°C for three days and the number of adults per plate was counted. Embryonic viability was measured as the number of surviving adults divided by the original number of embryos counted for each plate.

### Statistical analysis

All statistical tests were performed using GraphPad Prism 10.5.0 software. For comparison of two groups, significance was determined using an unpaired t-test. For comparison of three or more groups, significance was determined using a one-way ANOVA. In all figures error bars represent 95% confidence intervals (CI). ns indicates not significant; *, P < 0.05; **, P < 0.01; ***, P < 0.001; ****, P < 0.0001.

## Acknowledgements

We thank all members of the Seydoux, Cochella, and Wontakal labs as well as the Baltimore Worm Club for support and many helpful discussions. We thank the Weaver lab (UT Southwestern) for sharing the CED-3::HA strain and the Updike lab (MDI) for the GLH-1::GFP strain. We thank the Nathans lab (JHU) for sharing the OLLAS antibody. Several *C. elegans* strains were provided by the Caenorhabditis Genetics Center (CGC), which is supported by the National Institutes of Health Office of Research Infrastructure Programs (P40 OD010440). This work was funded by the National Institutes of Health (R37HD037047). G.S. is an investigator of the Howard Hughes Medical Institute.

---

**Figure S1.**
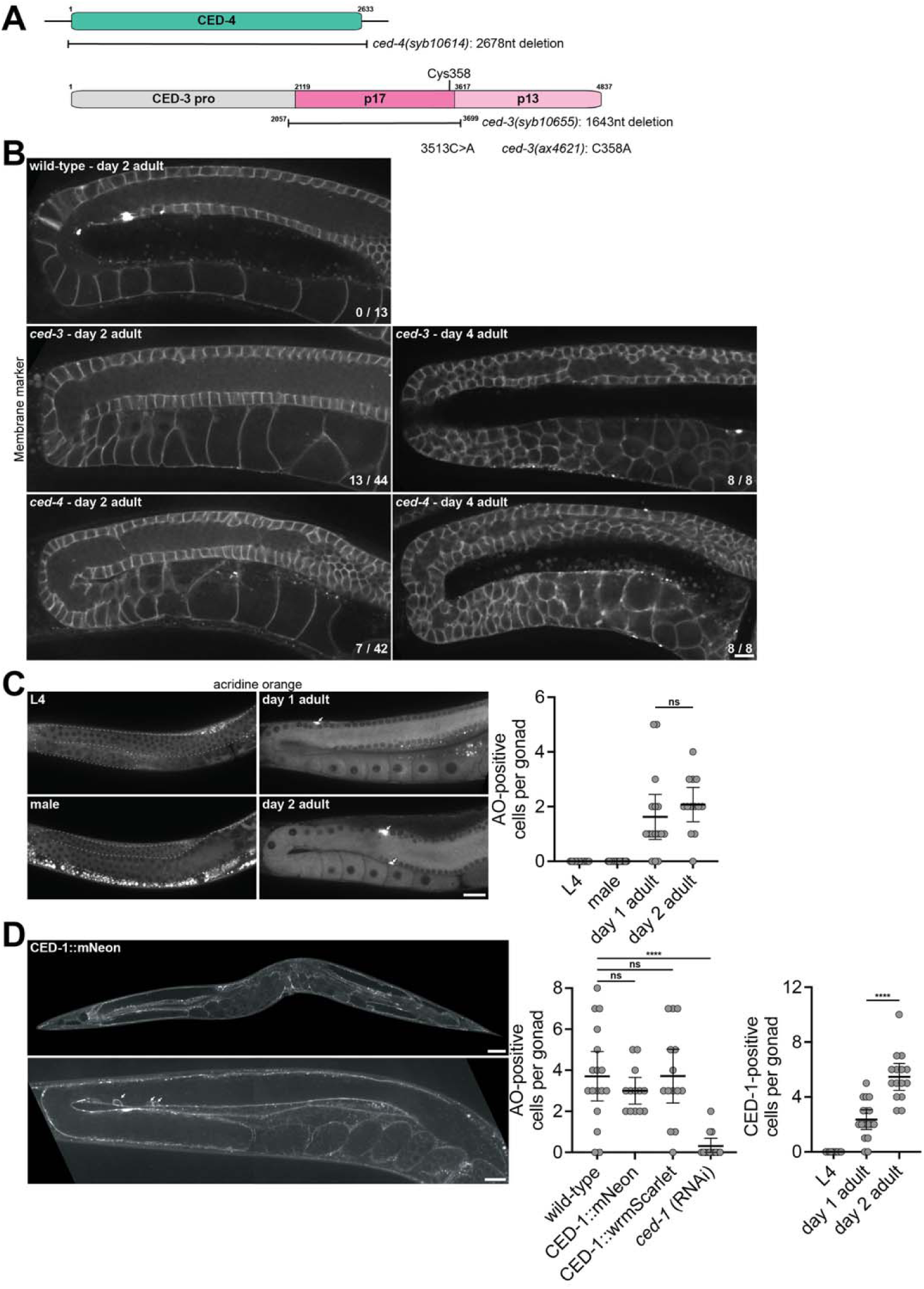
Germline cell death increases with age. A. Schematic depicting the *ced-3* and *ced-4* null mutant alleles used in this study. *ced-4(syb10614)* is a deletion of the entire *ced-4* coding sequence. *ced-3(syb10655)* removes the entire *ced-3* p17 catalytic domain. *ced-3(ax4621)* is a mutation of the catalytic cysteine 358 to alanine. B. Representative confocal micrographs of mCherry::PLC-1 PH domain (a plasma membrane marker) in day 2 or day 4 wild-type, *ced-3(syb10655)*, and *ced-4(syb10614)* mutant adults. Ratios at the bottom right of each image denote the number of times germlines with stacked oocytes or those smaller than wild-type were observed out of the total germlines imaged. C. Left: Representative confocal micrographs of acridine orange (AO) in L4 larva, adult hermaphrodite, and adult male germlines. Arrows denote AO-positive germ cells. Right: Quantification of the number of AO-positive cells per gonad arm. Error bars represent 95% CI for *n* ≥ *11* germlines. D. Left: Representative confocal micrographs of CED-1::mNeonGreen in day 2 adult hermaphrodites. Arrows denote CED-1-positive germ cells. Middle: Quantification of the number of AO-positive cells per gonad arm in each indicated genotype or condition. Error bars represent 95% CI for *n* ≥ *13* germlines. Right: Quantification of the number of CED-1-positive cells per gonad arm in L4 larvae versus day 1 and 2 adult hermaphrodites. Error bars represent 95% CI for *n* ≥ *10* germlines. Figure information: ****P < 0.0001; ns, not significant. Significance was determined using a one-way ANOVA (panel D, middle) or an unpaired t-test (all other panels). All images are single imaging planes. Scale bars = 10 μm (panel B), 20 μm (panel C, D, bottom), or 50 μm (panel D, top).

**Figure S2.**
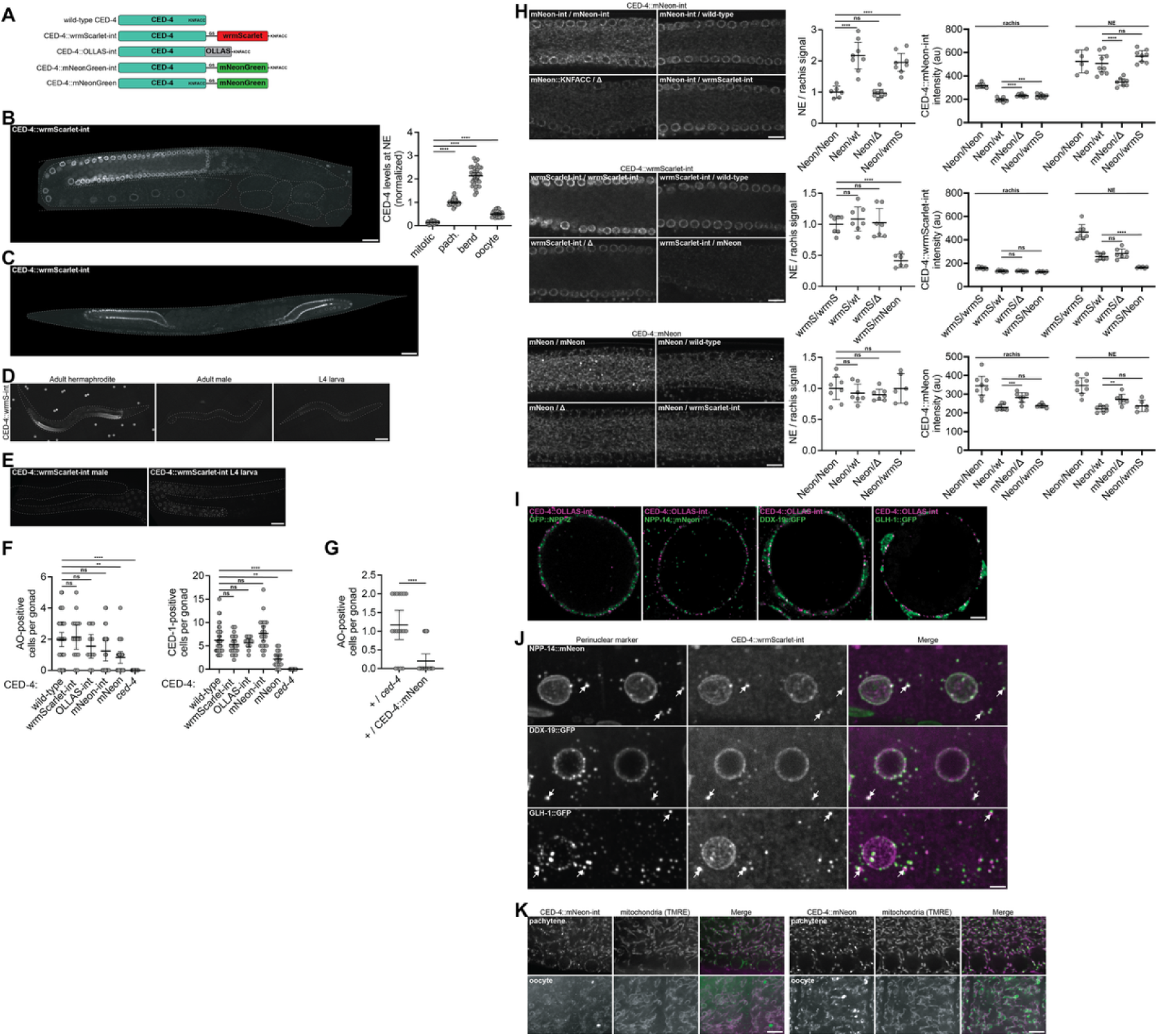
CED-4 localization to the nuclear envelope is correlated with cell death. A. Schematic depicting the tagging strategy for CED-4. The last six residues of wild-type CED-4 are “KNFACC”. CED-4::wrmScarlet-int, CED-4::OLLAS-int, and CED-4::mNeonGreen-int were generated by adding an internal tag 5′ of the last six residues. CED-4::mNeonGreen was generated by placing the mNeonGreen tag just before the stop codon. “GS” denotes a glycine-serine linker. B. Left: Representative confocal micrographs of the germline of a day 2 adult hermaphrodite expressing CED-4::wrmScarlet-int. Right: Quantification of CED-4 intensity at the NE in each indicated region of the germline. Error bars represent 95% CI for *n* ≥ *31* nuclei. C. Representative confocal micrograph of a day 2 adult hermaphrodite expressing CED-4::wrmScarlet-int. D. Representative confocal micrographs of CED-4::wrmScarlet-int in L4 larva versus adult hermaphrodites and males. Asterisks denote autofluorescent polystyrene beads used to support the coverslip (see Methods). E. Representative confocal micrographs of CED-4::wrmScarlet-int in L4 larva or adult male germlines. F. Left: Quantification of the number of acridine orange (AO)-positive cells per gonad arm in each indicated genotype. Error bars represent 95% CI for *n* ≥ *11* germlines. Right: Quantification of the number of CED-1-positive cells per gonad arm in each indicated genotype. Error bars represent 95% CI for *n* ≥ *11* germlines. G. Quantification of the number of AO-positive cells per gonad arm in each indicated genotype. Error bars represent 95% CI for *n* ≥ *18* germlines. H. Left: Representative confocal micrographs of each indicated tagged CED-4 construct crossed with wild-type CED-4, the *ced-4(syb10614)* null mutant, or another tagged CED-4 as indicated. Images are cross sections of the pachytene germline. Middle: Quantification of NE to rachis ratio for each condition. Error bars represent 95% CI for *n* ≥ *6* germlines. Right: Raw values for the intensity of each construct at the NE or in the rachis. Error bars represent 95% CI for *n* ≥ *6* germlines. I. Representative U-ExM micrographs of CED-4::wrmScarlet-int versus the symmetric nucleoporin GFP::NPP-2, the cytoplasmic nucleoporin NPP-14::mNeonGreen, the D granule marker DDX-19::GFP, or the P granule marker GLH-1::GFP. Images are cross sections of pachytene nuclei. J. Representative confocal micrographs of CED-4::wrmScarlet-int versus NPP-14::mNeonGreen, DDX-19::GFP; or GLH-1::GFP. Images are cross sections of -3 and -4 position oocytes. Arrows denote overlap or not of CED-4 with granules. K. Representative confocal micrographs of CED-4::mNeonGreen-int or CED-4::mNeonGreen versus the luminal mitochondrial marker TMRE. Images are cross sections of nuclei and the rachis in the pachytene germline or oocytes. Figure information: ****P < 0.0001; ***P < 0.001; **P < 0.01; ns, not significant. Significance was determined using an unpaired t-test (panel G) or a one-way ANOVA (all other panels). All images are single imaging planes. Scale bars = 1 μm (panel I), 5 μm (panels J and K), 10 μm (panel H), 20 μm (panels B and E), 50 μm (panel C), or 100 μm (panel D).

**Figure S3.**
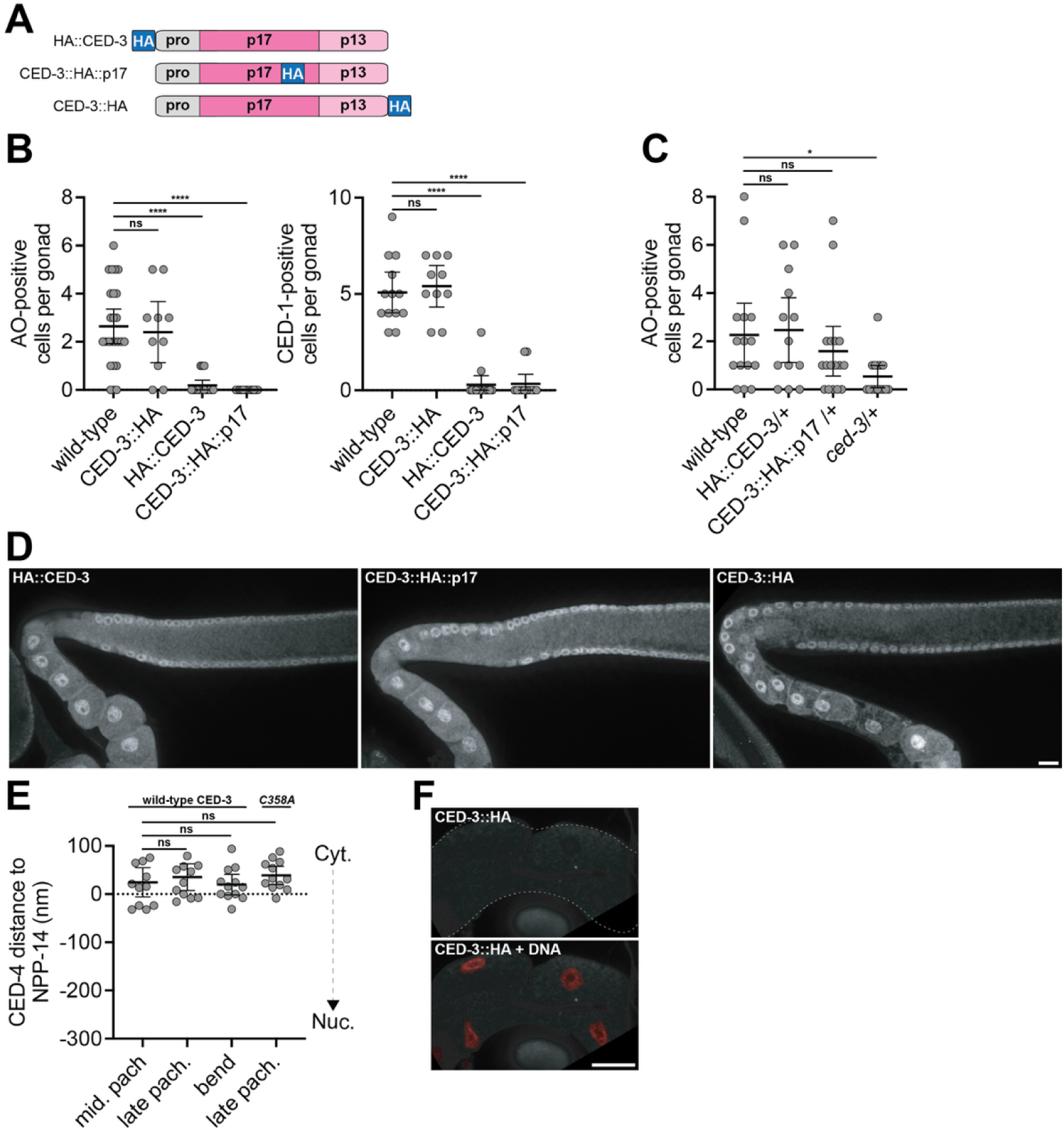
HA::CED-3 and CED-3::HA::p17 can be rescued with a wild-type copy of CED-3. A. Schematic depicting placement of HA tags to visualize the three CED-3 cleavage products. B. Left: Quantification of the number of acridine orange (AO)-positive cells per gonad arm in each indicated genotype. Error bars represent 95% CI for *n* ≥ *10* germlines. Right: Quantification of the number of CED-1-positive cells per gonad arm in each indicated genotype. Error bars represent 95% CI for *n* ≥ *11* germlines. C. Quantification of the number of AO-positive cells per gonad arm in each indicated genotype. Error bars represent 95% CI for *n* ≥ *13* germlines. D. Representative confocal micrographs of HA::CED-3, CED-3::HA::p17, or CED-3::HA in day 2 adult hermaphrodite germlines. E. Quantification of the distance between CED-4 and the nucleoporin NPP-14 in wild-type versus *ced-3(C358A)* catalytic mutants. Mid. pach. = mid-pachytene, late pach. = late pachytene. The average NPP-14 localization is set at 0; negative values indicate that CED-4 is relatively closer to the nucleoplasm, and positive values indicate that CED-4 is relatively closer to the cytoplasm. Error bars represent 95% CI for *n = 12* nuclei. F. Representative confocal micrographs of CED-3::HA in the intestine of a day 2 adult hermaphrodite. Figure information: ****P < 0.0001; *P < 0.05; ns, not significant. Significance was determined using a one-way ANOVA. All images are single imaging planes. Scale bars = 10 μm (panel D) or 20 μm (panel F).

**Figure S4.**
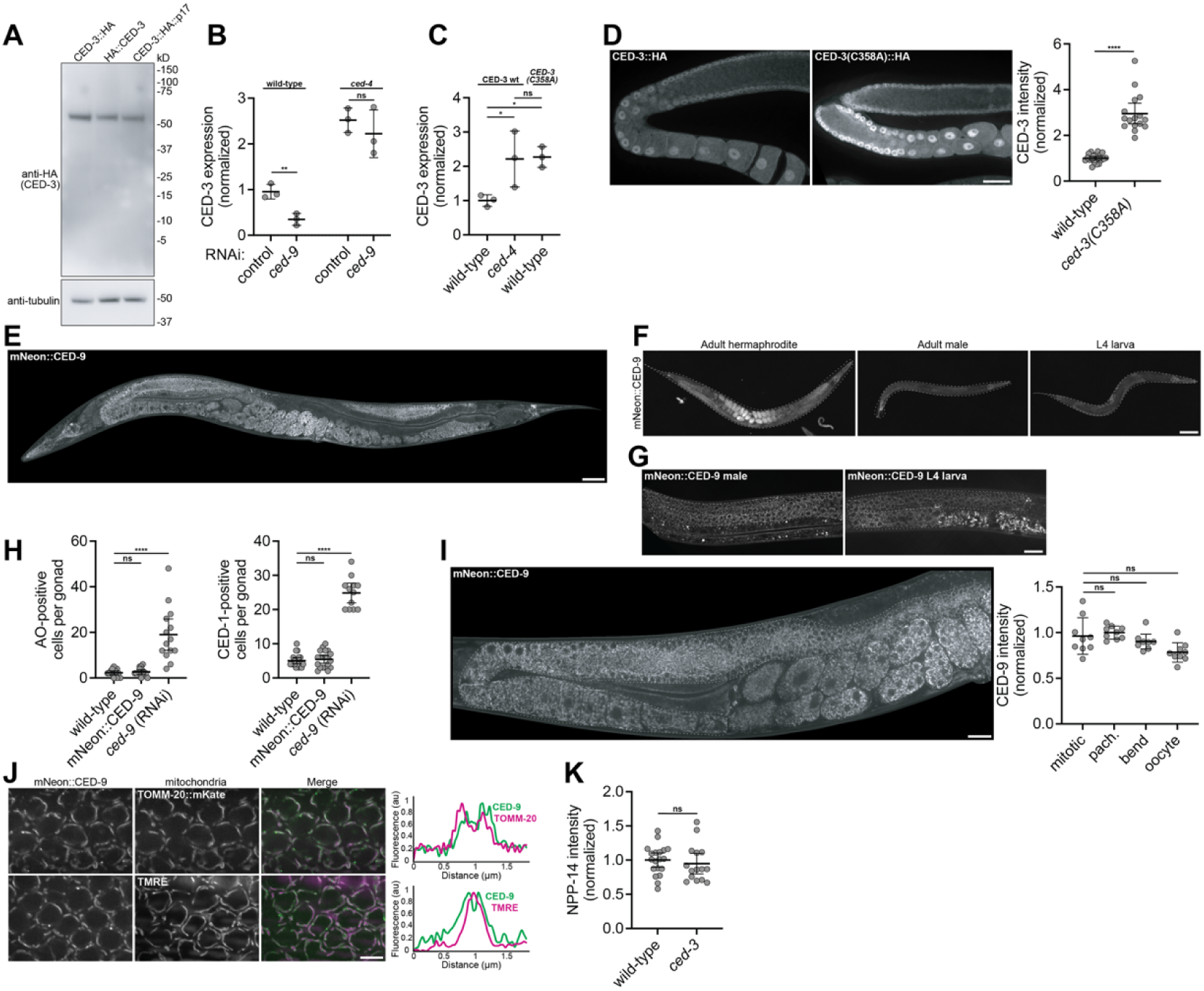
CED-9 is ubiquitously expressed and localizes to mitochondria. A. Representative western blot analysis of the indicated HA-tagged CED-3 constructs in day 2 adults. HA::CED-3 and CED-3::HA::p17 samples are from heterozygous animals with one copy of wild-type CED-3. B. Western quantification of CED-3::HA expression in wild-type versus *ced-4(syb10614)* null mutants following *ced-9* RNAi. Values are normalized to tubulin as a loading control. Error bars represent 95% CI for N = 3 independent experiments. C. Western quantification of wild-type CED-3 expression in wild-type or *ced-4(syb10614)* null mutants versus *CED-3(C358A).* Values are normalized to tubulin as a loading control. Error bars represent 95% CI for N = 3 independent experiments. D. Left: Representative confocal micrographs of CED-3::HA or CED-3(C358A)::HA in the germlines of day 2 adult hermaphrodites. Right: Quantification of CED-3 levels in the late pachytene germline. Error bars represent 95% CI for *n* ≥ *16* germlines. E. Representative confocal micrographs of a day 2 adult hermaphrodite expressing mNeonGreen::CED-9. F. Representative confocal micrographs of mNeonGreen::CED-9 in L4 larva versus an adult hermaphrodite and male. G. Representative confocal micrographs of mNeonGreen::CED-9 in L4 larva or adult male germlines. H. Left: Quantification of the number of acridine orange (AO)-positive cells per gonad arm in each indicated genotype or condition. Error bars represent 95% CI for *n* ≥ *14* germlines. Right: Quantification of the number of CED-1-positive cells per gonad arm in each indicated genotype or condition. Error bars represent 95% CI for *n* ≥ *12* germlines. I. Left: Representative confocal micrographs of the germline of a day 2 adult hermaphrodite expressing mNeonGreen::CED-9. Right: Quantification of CED-9 intensity in each indicated germline region. Values are normalized to the pachytene region. Error bars represent 95% CI for *n = 9* germlines. J. Left: Representative confocal micrographs of mNeonGreen::CED-9 versus the mitochondrial outer membrane protein TOMM-20::mKate or the luminal mitochondrial marker TMRE. Images are cross sections of pachytene nuclei. Right: Line scan analysis of CED-9 versus each mitochondrial marker. K. Quantification of NPP-14::mNeonGreen intensity in wild-type versus *ced-3(syb10655)* mutant late pachytene germlines. Error bars represent 95% CI for *n* ≥ *15* germlines. Figure information: ****P < 0.0001; **P < 0.01; *P < 0.05; ns, not significant. Significance was determined using a one-way ANOVA (panels C, H, and I) or an unpaired t-test (all other panels). All images are single imaging planes. Scale bars = 5 μm (panel J), 20 μm (panels D, G, and I), 50 μm (panel E), or 100 μm (panel F).

**Figure S5.**
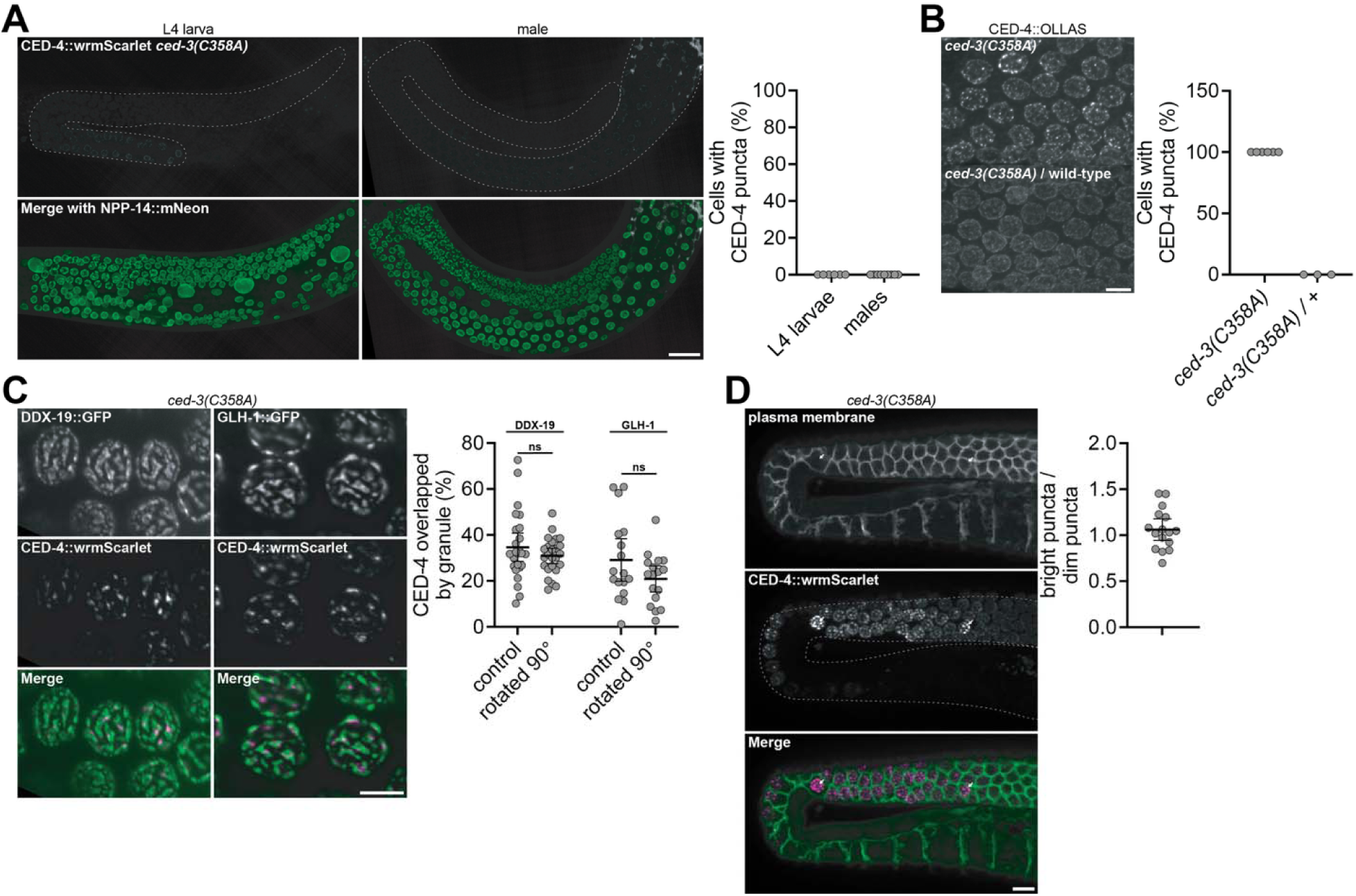
The degree of CED-3(C358A)/CED-4 puncta formation is stochastic. A. Left: Representative confocal micrograph of CED-4::wrmScarlet versus NPP-14::mNeonGreen in *ced-3(C358A)* mutant L4 larva and male germlines. Right: Quantification of the percent of late pachytene nuclei with foci. *n* ≥ *6* germlines. B. Left: Representative confocal micrographs of CED-4::OLLAS in a homozygous *ced-3(C358A)* mutant or a heterozygous *ced-3(C358A)* mutant crossed with wild-type *ced-3*. Images are germline bend nuclei. Right: Quantification of the percent of late pachytene nuclei with foci. *n* ≥ *3* germlines. C. Left: Representative confocal micrograph of CED-4::wrmScarlet versus the D granule marker DDX-19::GFP or the P granule marker GLH-1::GFP in a *ced-3(C358A)* mutant. Images are late pachytene nuclei. Right: Quantification of CED-4 foci overlapped by D or P granules. Error bars represent 95% CI for *n* ≥ *17* nuclei. D. Left: Representative confocal micrograph of CED-4::wrmScarlet versus the plasma membrane marker GFP::PLC-1 PH domain in a *ced-3(C358A)* mutant. Arrows denote germ cells with bright CED-3(C358A)/CED-4 complexes. Right: Quantification of the cell volume for germ cells with bright/intense complexes relative to that of adjacent cells with dim complexes. Measurements are from *n = 16* cells. Figure information: ns, not significant. Significance was determined using an unpaired t-test. Images in panels A and B are maximum intensity projections; all other images are single imaging planes. Scale bars = 5 μm (panels B and C), 10 μm (panel D), or 20 μm (panel A).

**Figure S6.**
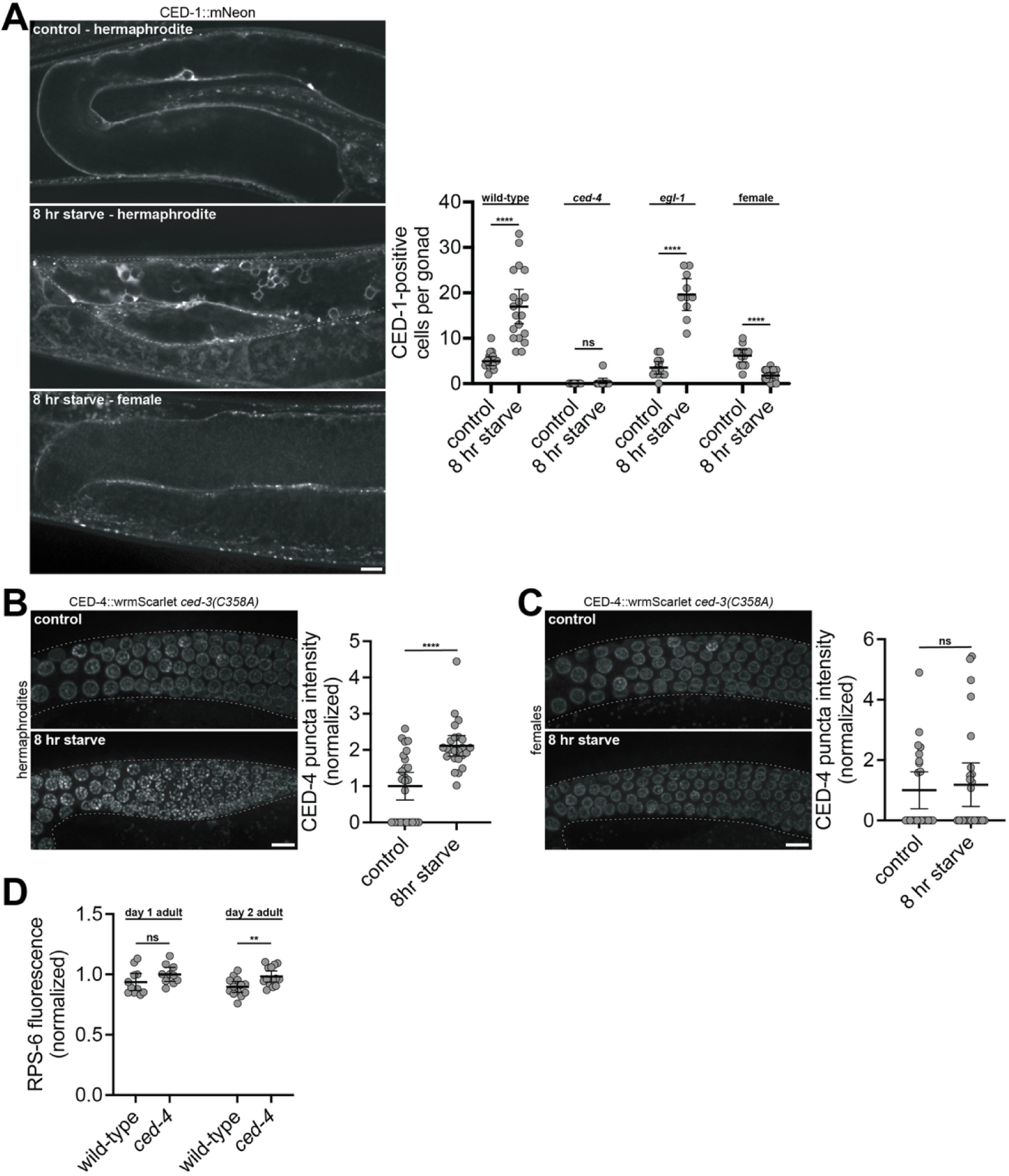
CED-3(C358A)/CED-4 complexes are enhanced during starvation. A. Left: Representative confocal micrographs of CED-1::mNeonGreen in fed (control) day 2 hermaphrodites versus hermaphrodites and females starved for 8 hr. Right: Quantification of the number of CED-1-positive germ cells in fed versus starved females, or hermaphrodites, of each indicated genotype. Error bars represent 95% CI for *n* ≥ *10* germlines. B. Left: Representative confocal micrographs of CED-4::wrmScarlet in a *ced-3(C358A)* catalytic mutant in fed day 1 hermaphrodites versus those starved for 8 hr. Right: Quantification of CED-3(C358A)/CED-4 complex intensity. Error bars represent 95% CI for *n* ≥ *24* nuclei. C. Left: Representative confocal micrographs of CED-4::wrmScarlet in a *ced-3(C358A)* catalytic mutant in fed day 1 females versus those starved for 8 hr. Right: Quantification of CED-3(C358A)/CED-4 complex intensity. Error bars represent 95% CI for *n* ≥ *22* nuclei. D. Normalized quantification of ribosome levels (measured by fluorescence of the ribosome subunit RPS-6) in day 1 and day 2 adult wild-type versus *ced-4(syb10614)* mutant pachytene germlines. Error bars represent 95% CI for *n* ≥ *10* germlines. Figure information: ****P < 0.0001; ***P < 0.001; **P < 0.01; *P < 0.05; ns, not significant. Significance was determined using an unpaired t-test (panel D) or a one-way ANOVA (all other panels). Images in panel A are single imaging planes; images in all other panels are maximum intensity projections. Scale bars = 10 μm.

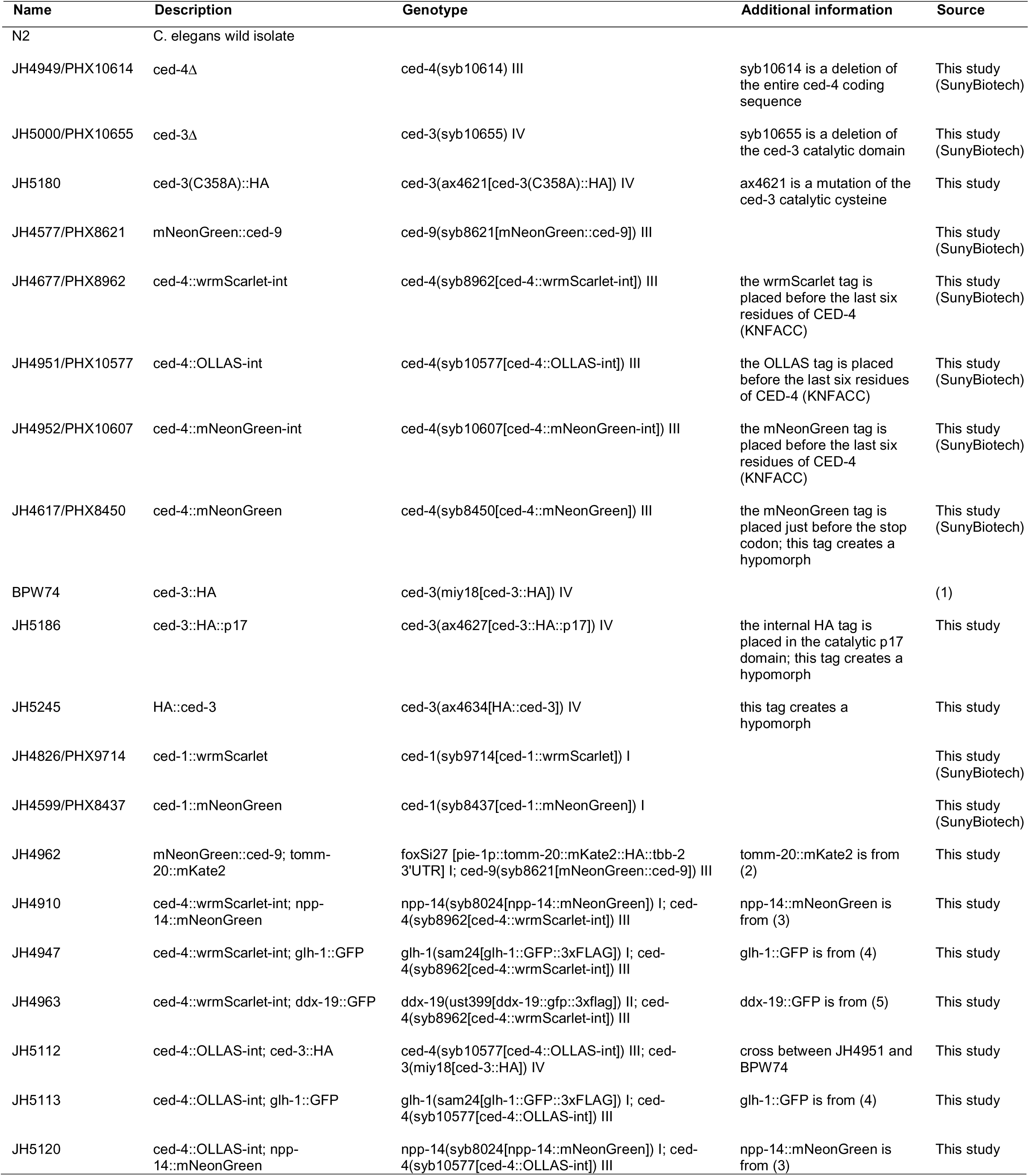
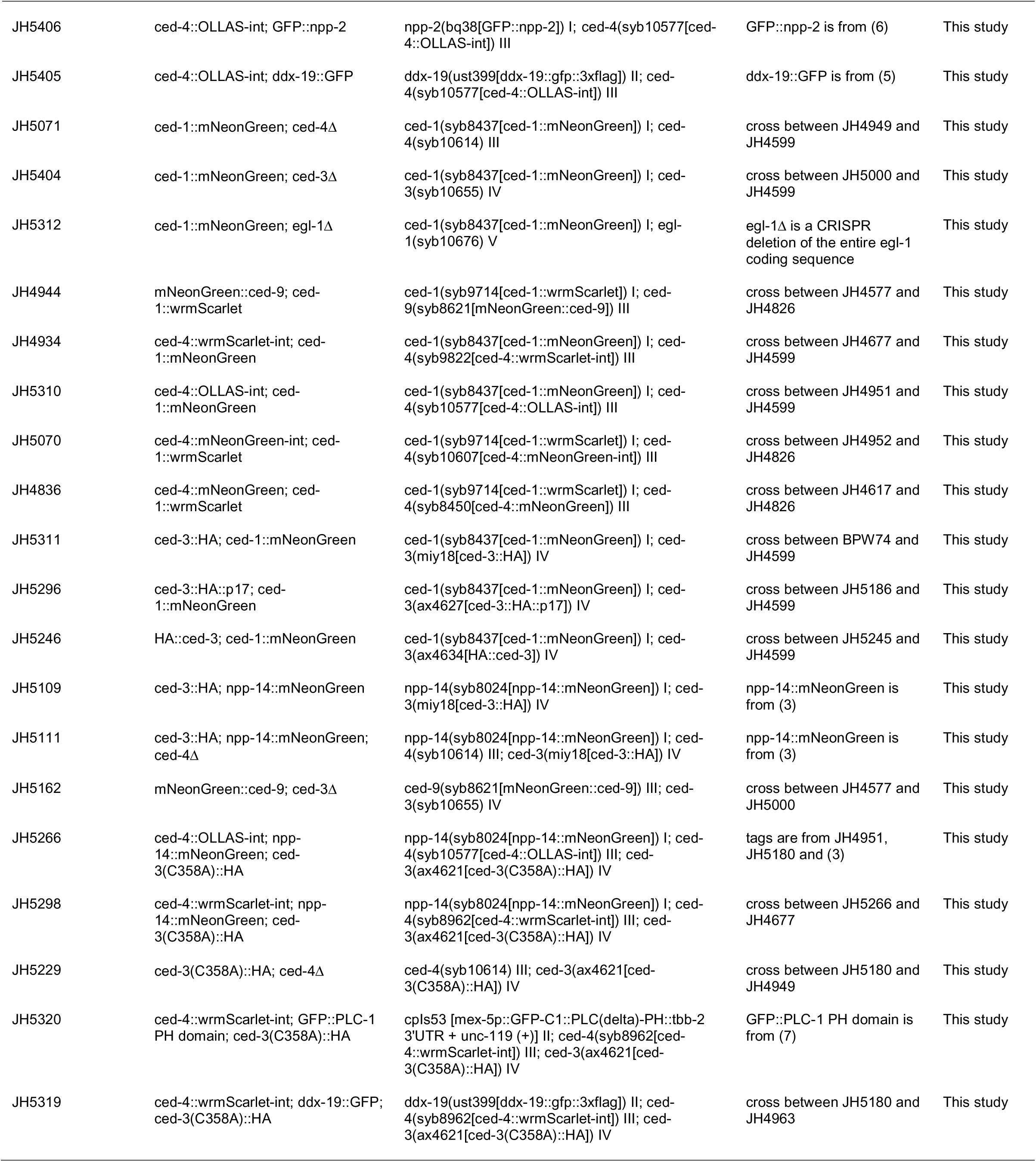
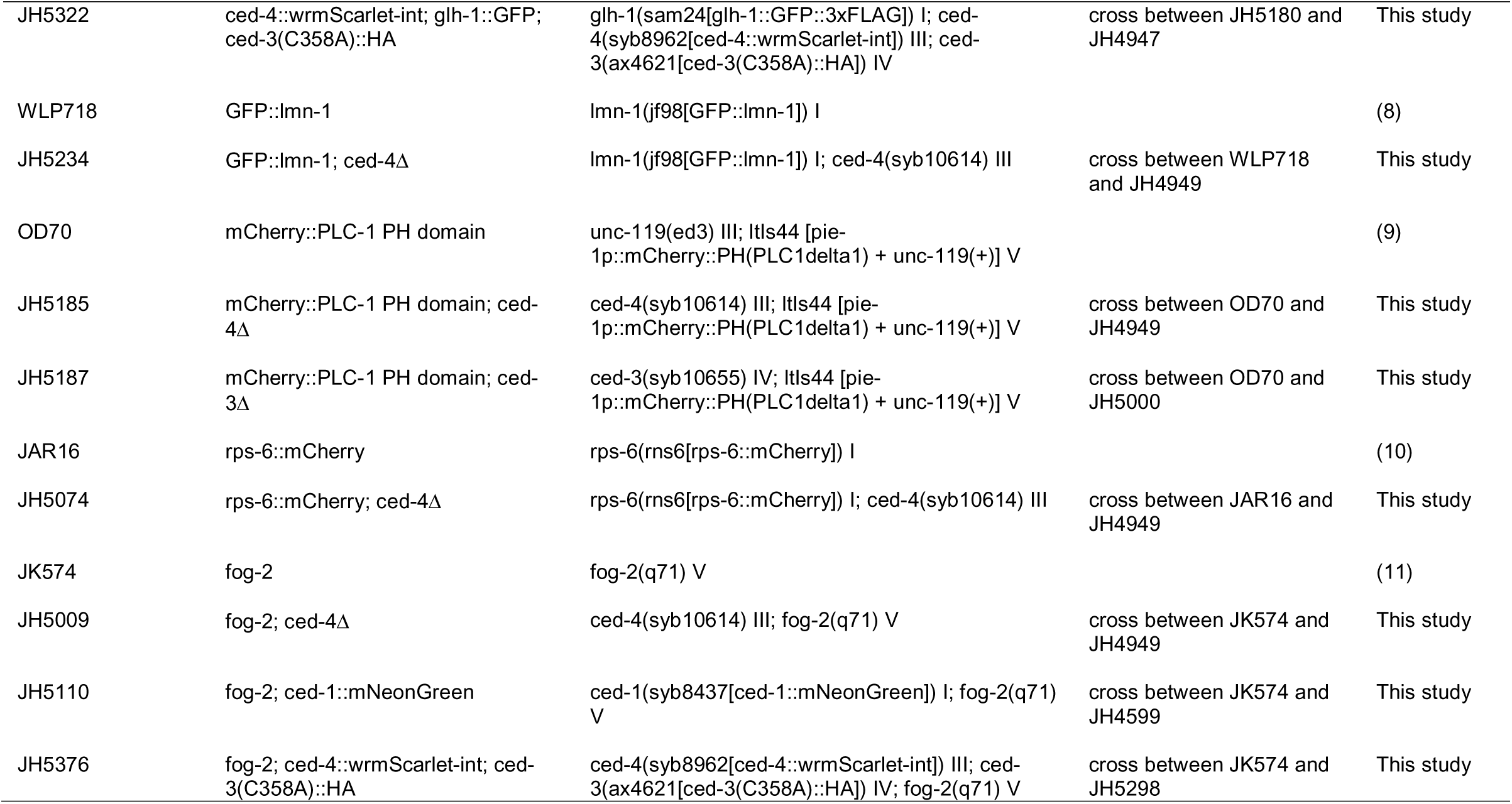

| **Name** | **Description** | **Genotype** | **Additional information** | **Source** |
|---|---|---|---|---|
| N2 | C. elegans wild isolate |  |  |  |
| JH4949/PHX10614 | ced-4Δ | ced-4(syb10614) III | syb10614 is a deletion of the entire ced-4 coding sequence | This study (SunyBiotech) |
| JH5000/PHX10655 | ced-3Δ | ced-3(syb10655) IV | syb10655 is a deletion of the ced-3 catalytic domain | This study (SunyBiotech) |
| JH5180 | ced-3(C358A)::HA | ced-3(ax4621[ced-3(C358A)::HA]) IV | ax4621 is a mutation of the ced-3 catalytic cysteine | This study |
| JH4577/PHX8621 | mNeonGreen::ced-9 | ced-9(syb8621[mNeonGreen::ced-9]) III |  | This study (SunyBiotech) |
| JH4677/PHX8962 | ced-4::wrmScarlet-int | ced-4(syb8962[ced-4::wrmScarlet-int]) III | the wrmScarlet tag is placed before the last six residues of CED-4 (KNFACC) | This study (SunyBiotech) |
| JH4951/PHX10577 | ced-4::OLLAS-int | ced-4(syb10577[ced-4::OLLAS-int]) III | the OLLAS tag is placed before the last six residues of CED-4 (KNFACC) | This study (SunyBiotech) |
| JH4952/PHX10607 | ced-4::mNeonGreen-int | ced-4(syb10607[ced-4::mNeonGreen-int]) III | the mNeonGreen tag is placed before the last six residues of CED-4 (KNFACC) | This study (SunyBiotech) |
| JH4617/PHX8450 | ced-4::mNeonGreen | ced-4(syb8450[ced-4::mNeonGreen]) III | the mNeonGreen tag is placed just before the stop codon; this tag creates a hypomorph | This study (SunyBiotech) |
| BPW74 | ced-3::HA | ced-3(miy18[ced-3::HA]) IV |  | (1) |
| JH5186 | ced-3::HA::p17 | ced-3(ax4627[ced-3::HA::p17]) IV | the internal HA tag is placed in the catalytic p17 domain; this tag creates a hypomorph | This study |
| JH5245 | HA::ced-3 | ced-3(ax4634[HA::ced-3]) IV | this tag creates a hypomorph | This study |
| JH4826/PHX9714 | ced-1::wrmScarlet | ced-1(syb9714[ced-1::wrmScarlet]) I |  | This study (SunyBiotech) |
| JH4599/PHX8437 | ced-1::mNeonGreen | ced-1(syb8437[ced-1::mNeonGreen]) I |  | This study (SunyBiotech) |
| JH4962 | mNeonGreen::ced-9; tomm-20::mKate2 | foxSi27 [pie-1p::tomm-20::mKate2::HA::tbb-2 3'UTR] I; ced-9(syb8621[mNeonGreen::ced-9]) III | tomm-20::mKate2 is from (2) | This study |
| JH4910 | ced-4::wrmScarlet-int; npp-14::mNeonGreen | npp-14(syb8024[npp-14::mNeonGreen]) I; ced-4(syb8962[ced-4::wrmScarlet-int]) III | npp-14::mNeonGreen is from (3) | This study |
| JH4947 | ced-4::wrmScarlet-int; glh-1::GFP | glh-1(sam24[glh-1::GFP::3xFLAG]) I; ced-4(syb8962[ced-4::wrmScarlet-int]) III | glh-1::GFP is from (4) | This study |
| JH4963 | ced-4::wrmScarlet-int; ddx-19::GFP | ddx-19(ust399[ddx-19::gfp::3xflag]) II; ced-4(syb8962[ced-4::wrmScarlet-int]) III | ddx-19::GFP is from (5) | This study |
| JH5112 | ced-4::OLLAS-int; ced-3::HA | ced-4(syb10577[ced-4::OLLAS-int]) III; ced-3(miy18[ced-3::HA]) IV | cross between JH4951 and BPW74 | This study |
| JH5113 | ced-4::OLLAS-int; glh-1::GFP | glh-1(sam24[glh-1::GFP::3xFLAG]) I; ced-4(syb10577[ced-4::OLLAS-int]) III | glh-1::GFP is from (4) | This study |
| JH5120 | ced-4::OLLAS-int; npp-14::mNeonGreen | npp-14(syb8024[npp-14::mNeonGreen]) I; ced-4(syb10577[ced-4::OLLAS-int]) III | npp-14::mNeonGreen is from (3) | This study |
| JH5406 | ced-4::OLLAS-int; GFP::npp-2 | npp-2(bq38[GFP::npp-2]) I; ced-4(syb10577[ced-4::OLLAS-int]) III | GFP::npp-2 is from (6) | This study |
| JH5405 | ced-4::OLLAS-int; ddx-19::GFP | ddx-19(ust399[ddx-19::gfp::3xflag]) II; ced-4(syb10577[ced-4::OLLAS-int]) III | ddx-19::GFP is from (5) | This study |
| JH5071 | ced-1::mNeonGreen; ced-4Δ | ced-1(syb8437[ced-1::mNeonGreen]) I; ced-4(syb10614) III | cross between JH4949 and JH4599 | This study |
| JH5404 | ced-1::mNeonGreen; ced-3Δ | ced-1(syb8437[ced-1::mNeonGreen]) I; ced-3(syb10655) IV | cross between JH5000 and JH4599 | This study |
| JH5312 | ced-1::mNeonGreen; egl-1Δ | ced-1(syb8437[ced-1::mNeonGreen]) I; egl-1(syb10676) V | egl-1Δ is a CRISPR deletion of the entire egl-1 coding sequence | This study |
| JH4944 | mNeonGreen::ced-9; ced-1::wrmScarlet | ced-1(syb9714[ced-1::wrmScarlet]) I; ced-9(syb8621[mNeonGreen::ced-9]) III | cross between JH4577 and JH4826 | This study |
| JH4934 | ced-4::wrmScarlet-int; ced-1::mNeonGreen | ced-1(syb8437[ced-1::mNeonGreen]) I; ced-4(syb9822[ced-4::wrmScarlet-int]) III | cross between JH4677 and JH4599 | This study |
| JH5310 | ced-4::OLLAS-int; ced-1::mNeonGreen | ced-1(syb8437[ced-1::mNeonGreen]) I; ced-4(syb10577[ced-4::OLLAS-int]) III | cross between JH4951 and JH4599 | This study |
| JH5070 | ced-4::mNeonGreen-int; ced-1::wrmScarlet | ced-1(syb9714[ced-1::wrmScarlet]) I; ced-4(syb10607[ced-4::mNeonGreen-int]) III | cross between JH4952 and JH4826 | This study |
| JH4836 | ced-4::mNeonGreen; ced-1::wrmScarlet | ced-1(syb9714[ced-1::wrmScarlet]) I; ced-4(syb8450[ced-4::mNeonGreen]) III | cross between JH4617 and JH4826 | This study |
| JH5311 | ced-3::HA; ced-1::mNeonGreen | ced-1(syb8437[ced-1::mNeonGreen]) I; ced-3(miy18[ced-3::HA]) IV | cross between BPW74 and JH4599 | This study |
| JH5296 | ced-3::HA::p17; ced-1::mNeonGreen | ced-1(syb8437[ced-1::mNeonGreen]) I; ced-3(ax4627[ced-3::HA::p17]) IV | cross between JH5186 and JH4599 | This study |
| JH5246 | HA::ced-3; ced-1::mNeonGreen | ced-1(syb8437[ced-1::mNeonGreen]) I; ced-3(ax4634[HA::ced-3]) IV | cross between JH5245 and JH4599 | This study |
| JH5109 | ced-3::HA; npp-14::mNeonGreen | npp-14(syb8024[npp-14::mNeonGreen]) I; ced-3(miy18[ced-3::HA]) IV | npp-14::mNeonGreen is from (3) | This study |
| JH5111 | ced-3::HA; npp-14::mNeonGreen; ced-4Δ | npp-14(syb8024[npp-14::mNeonGreen]) I; ced-4(syb10614) III; ced-3(miy18[ced-3::HA]) IV | npp-14::mNeonGreen is from (3) | This study |
| JH5162 | mNeonGreen::ced-9; ced-3Δ | ced-9(syb8621[mNeonGreen::ced-9]) III; ced-3(syb10655) IV | cross between JH4577 and JH5000 | This study |
| JH5266 | ced-4::OLLAS-int; npp-14::mNeonGreen; ced-3(C358A)::HA | npp-14(syb8024[npp-14::mNeonGreen]) I; ced-4(syb10577[ced-4::OLLAS-int]) III; ced-3(ax4621[ced-3(C358A)::HA]) IV | tags are from JH4951, JH5180 and (3) | This study |
| JH5298 | ced-4::wrmScarlet-int; npp-14::mNeonGreen; ced-3(C358A)::HA | npp-14(syb8024[npp-14::mNeonGreen]) I; ced-4(syb8962[ced-4::wrmScarlet-int]) III; ced-3(ax4621[ced-3(C358A)::HA]) IV | cross between JH5266 and JH4677 | This study |
| JH5229 | ced-3(C358A)::HA; ced-4Δ | ced-4(syb10614) III; ced-3(ax4621[ced-3(C358A)::HA]) IV | cross between JH5180 and JH4949 | This study |
| JH5320 | ced-4::wrmScarlet-int; GFP::PLC-1 PH domain; ced-3(C358A)::HA | cpIs53 [mex-5p::GFP-C1::PLC(delta)-PH::tbb-2 3'UTR + unc-119 (+)] II; ced-4(syb8962[ced-4::wrmScarlet-int]) III; ced-3(ax4621[ced-3(C358A)::HA]) IV | GFP::PLC-1 PH domain is from (7) | This study |
| JH5319 | ced-4::wrmScarlet-int; ddx-19::GFP; ced-3(C358A)::HA | ddx-19(ust399[ddx-19::gfp::3xflag]) II; ced-4(syb8962[ced-4::wrmScarlet-int]) III; ced-3(ax4621[ced-3(C358A)::HA]) IV | cross between JH5180 and JH4963 | This study |
| JH5322 | ced-4::wrmScarlet-int; glh-1::GFP; ced-3(C358A)::HA | glh-1(sam24[glh-1::GFP::3xFLAG]) I; ced-4(syb8962[ced-4::wrmScarlet-int]) III; ced-3(ax4621[ced-3(C358A)::HA]) IV | cross between JH5180 and JH4947 | This study |
| WLP718 | GFP::lmn-1 | lmn-1(jf98[GFP::lmn-1]) I |  | (8) |
| JH5234 | GFP::lmn-1; ced-4Δ | lmn-1(jf98[GFP::lmn-1]) I; ced-4(syb10614) III | cross between WLP718 and JH4949 | This study |
| OD70 | mCherry::PLC-1 PH domain | unc-119(ed3) III; ltIs44 [pie-1p::mCherry::PH(PLC1delta1) + unc-119(+)] V |  | (9) |
| JH5185 | mCherry::PLC-1 PH domain; ced-4Δ | ced-4(syb10614) III; ltIs44 [pie-1p::mCherry::PH(PLC1delta1) + unc-119(+)] V | cross between OD70 and JH4949 | This study |
| JH5187 | mCherry::PLC-1 PH domain; ced-3Δ | ced-3(syb10655) IV; ltIs44 [pie-1p::mCherry::PH(PLC1delta1) + unc-119(+)] V | cross between OD70 and JH5000 | This study |
| JAR16 | rps-6::mCherry | rps-6(rns6[rps-6::mCherry]) I |  | (10) |
| JH5074 | rps-6::mCherry; ced-4Δ | rps-6(rns6[rps-6::mCherry]) I; ced-4(syb10614) III | cross between JAR16 and JH4949 | This study |
| JK574 | fog-2 | fog-2(q71) V |  | (11) |
| JH5009 | fog-2; ced-4Δ | ced-4(syb10614) III; fog-2(q71) V | cross between JK574 and JH4949 | This study |
| JH5110 | fog-2; ced-1::mNeonGreen | ced-1(syb8437[ced-1::mNeonGreen]) I; fog-2(q71) V | cross between JK574 and JH4599 | This study |
| JH5376 | fog-2; ced-4::wrmScarlet-int; ced-3(C358A)::HA | ced-4(syb8962[ced-4::wrmScarlet-int]) III; ced-3(ax4621[ced-3(C358A)::HA]) IV; fog-2(q71) V | cross between JK574 and JH5298 | This study |

